# Parameter estimation via physics-informed neural networks with identifiability analysis for moment-closure models of stochastic reaction networks

**DOI:** 10.64898/2026.12.13.773697

**Authors:** Kannon Hossain, Roger Sidje, Fahad Mostafa

## Abstract

Moment-closure approximations transform the moment equations derived from the chemical master equation (CME) into a finite, closed system of ordinary differential equations (ODEs), offering an efficient alternative to computationally intensive stochastic simulations. The estimation of reaction rate parameters from sparse, noisy, or partially observed time-series data remains a significant challenge in computational biology. This study combines moment-closure ODEs with a physics-informed neural network (PINN) approach to estimate unknown reaction rate parameters and infer moment trajectories using only observed first moment data. Because close fits to trajectories do not guarantee parameter recovery, a local practical identifiability analysis is conducted to assess whether the available data can identify the estimated parameters locally using the Fisher Information Matrix (FIM). The proposed framework is evaluated using three test cases: the Lotka-Volterra system, a gene expression network, and an SIR epidemic model. For the Lotka-Volterra and gene expression cases, all parameters are recovered accurately, and the FIM confirms local practical identifiability. In contrast, the SIR epidemic model shows practical unidentifiability for certain parameters that cannot be reliably estimated.

## 1 Introduction

Mathematical and computational models are increasingly used in the scientific investigation of biological processes [1, 2]. These models help build forecasting and descriptive tools [3, 4] and enhance understanding of interactions among system variables [5]. The conventional approach for constructing mathematical models of biological systems, referred to as the mechanistic model strategy [4], encodes established biological mechanisms into systems of partial or ordinary differential equations using appropriate kinetic laws, such as the law of mass action [6]. However, several studies [7–9] have shown that chemical reactions within cells, particularly when some reactant species are present in low molecular numbers, are subject to random fluctuations and cannot be accurately represented by traditional ODEs. The most widely adopted models for stochastic fluctuations use continuous-time Markov chains (CTMCs) [10]. A significant limitation of CTMCs is that analytical or computational analysis becomes highly challenging, especially when the reaction network includes more than a few chemical species. The chemical master equation (CME), which characterizes the time evolution of the continuous-time Markov chain (CTMC) probability distribution, is computationally tractable only for the simplest systems, in contrast to most approximation methods, which remain computationally expensive [11–21]. As an alternative, a computationally tractable approach approximates the CME solution by representing the probability distribution in terms of its moments [22–28]. In this framework, the moment equations derived from the CME are ODEs that require further approximations for their solution. These approximations, known as moment-closure, can assume various forms depending on the underlying probability distributions [25].

Moment-closure ODE models contain unknown parameters that require accurate and efficient estimation. Therefore, a central challenge in systems biology is the estimation of unknown model parameters, such as rate constants or initial concentrations, which are essential for predicting model dynamics [29]. Parameter estimation depends on observations of the system’s state variables. Experimental constraints frequently limit access to only a subset of these variables, thereby increasing the complexity of the estimation process. A range of optimization techniques has been investigated, including linear and non-linear least-squares fitting [30, 31], genetic algorithms [32], evolutionary computation [33], control theory-based approaches [34], Bayesian inference [35, 36], and tensor-based methods [37, 38]. Although these methods are viable, they often become unstable with noisy, partial observations or stiff, highly coupled models. Furthermore, these approaches do not determine whether a close trajectory fit results in a truly informative parameter estimate. Recent advancements in machine learning, particularly neural ordinary differential equations (NODEs) [39, 40] and physics-informed neural networks (PINNs) [41–44], have introduced new methods for inverse problems by embedding mechanistic structures within the learning process, rather than treating inference as a conventional regression task. This strategy enforces the governing differential equations during training, using both data mismatch and physical consistency to guide parameter estimation. Despite these advances, technical constraints often result in biological reaction networks being only partially observable. In many cases, the scale of the model makes experimental data insufficient, leading to unidentifiable parameters [45] or parameters that are identifiable only within confidence intervals [46]. Furthermore, many systems biology models display sensitivity to parameter values that span several orders of magnitude and to parameter sloppiness [47, 48]. This complexity arises because the observable system is highly sensitive to a limited number of stiff parameter combinations but remains largely insensitive to many weaker ones. Thus, parameter estimation must address practical identifiability, which depends on both the quantity and quality of measured data [49, 50]. Furthermore, while a neural network may converge to a highly accurate parameter point estimate, this estimate may reside in a flat region of the objective surface [51]. Consequently, trajectory fitting should be complemented by a local practical identifiability analysis. Estimating the local FIM and deriving confidence intervals can reveal whether the data sufficiently constrain the estimated parameters [52].

Unlike previous PINN estimation studies [41, 42] that focus on deterministic models, this paper introduces an inverse PINN architecture that integrates moment-closure ODEs with an a posteriori local identifiability analysis. The proposed framework uses only observed first moment (mean) data to estimate unknown reaction rate parameters and simultaneously infer trajectories of both the observed first moment (mean) and the unobserved second moments (variances and covariances). The moment-closure ODEs are incorporated directly into the PINN loss function as residual penalties. This physical regularization mitigates measurement noise and helps recover moment trajectories, even with noisy, partially observed data. After parameter estimation, an FIM-based analysis assesses whether the available data support the fitted parameters. The eigensystem of the FIM is computed to elucidate the correlation structure and to identify poorly constrained directions in parameter space near the fitted parameters. Confidence intervals are then calculated for all identifiable parameters. The workflow is validated across three benchmark models, each with three distinct datasets, resulting in a total of nine experiments. These scenarios test the framework under noiseless, noisy, and partially noisy observations.

The remainder of the paper is organized as follows. Section 2 describes the methods and materials, including moment-closure approximations, the PINN-based estimation framework, background on practical identifiability analysis, confidence interval estimation, and the computational setup. Section 3 presents the numerical results for the three example models. Finally, Section 4 provides concluding remarks.

## 2 Methods and materials

### 2.1 Moment expansions and moment-closure approximations

We consider a general stochastic chemical or biochemical reaction network with *S* molecular species and *G* reactions. If *P* (*x, t*) is the probability that the system is in state *x* at time *t*, then the chemical master equation (CME) [53] is:

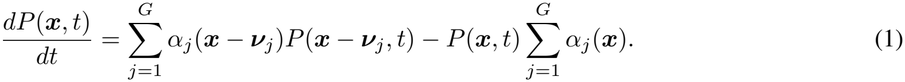

Computing the probability *P* (*x, t*) requires solving an infinite system of coupled ODEs, which is computationally expensive. Approximate methods such as finite-state projection [11], sliding windows [14], and tensor decomposition [15] have been proposed as alternatives. However, the number of equations grows exponentially even for a small number of species, limiting the practical applicability of these approximation methods. An alternative approach involves computing the statistical moments of the probability distribution governed by the CME. The ODE for the moments, which characterizes the time evolution of the system, can be derived from the CME [54] as follows:

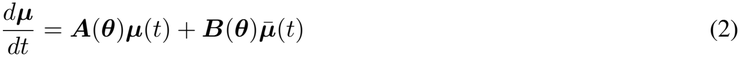

Here, ***μ***(*t*) denotes a vector of uncentered moments up to a specified order *r*, 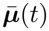 represents moments of order (*r* + 1), and ***θ*** is the parameter vector. The matrix ***A***(***θ***) includes all rows and columns associated with moments of order up to *r*, whereas ***B***(***θ***) contains terms that characterize the dependence of moments of order up to *r* on higher-order moments. Eq. (2) shows that the time evolution of ***μ***(*t*) depends on higher-order moments; therefore, ***μ***(*t*) cannot be determined without knowledge of 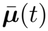. The infinite system of equations presented in Eq. (2) is commonly substituted with an approximate closed system as follows

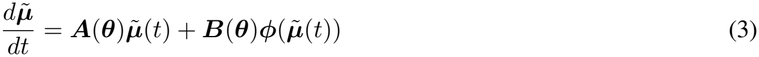

where 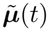 denotes an approximation of ***μ***(*t*). The function *ϕ* is typically selected based on assumptions regarding the underlying probability distribution. Common approaches include assuming that the centered moments or cumulants of order (*r* + 1) are zero [8, 55], or selecting *ϕ* according to normal-closure, Poisson-closure, log normal-closure, or derivative matching-closure [56]. The effectiveness of a closure is determined by the characteristics of the specific system, the model parameters, and the order *r* of the moment equations being closed. This dependence complicates the selection of an appropriate closure, as existing methods have often been developed through empirical approaches. Lee [27] shows that truncating at the second-order moment is sometimes more practical and computationally efficient than higher-order truncation for effectively capturing stochastic dynamics. In this study, normal-closure, also referred to as cumulant neglect moment-closure, is applied by assuming that the third order cumulants of the statistical distribution are zero. Based on the derivations in [26–28, 54, 57], the closed systems are derived as follows:

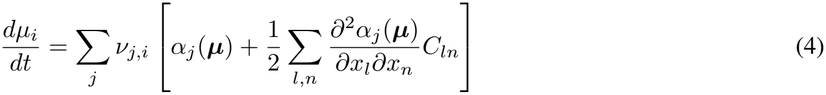

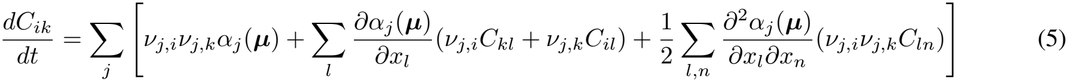

Here, *μ*_*i*_ denotes the first moment (mean), and *C*_*ik*_ represents the second-order central moment, which corresponds to the variance when *i* = *k* and the covariance when *i* ≠ *k*. While several toolboxes [58] are capable of computing moment dynamics, the present study uses the Julia package MomentClosure.jl [59] to derive the moment equations for each test case.

### 2.2 Moment-closure ordinary differential equations

We consider dynamical systems derived from the CME and approximated using moment-closure techniques. The resulting models are formulated as a system of ODEs that govern the continuous-time evolution of statistical moments.

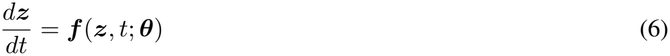

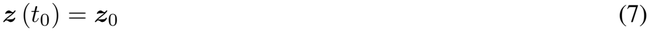

Here, the state *z* = [*μ*_*i*_, *C*_*ik*_]^T^ ∈ ℝ^*D*^ (1 ≤ *i* ≤ *S* and 1 ≤ *i* ≤ *k* ≤ *S*) denotes the moment state vector of dimension *D*. This vector includes the means *μ*_*i*_, the variances *C*_*ii*_, and the covariances *C*_*ik*_ for *i<k* among the *S* reacting species. Under the second-order approximation, the total dimension is *D* = *S* + (*S*(*S* + 1))*/*2. The vector ***θ*** ∈ ℝ^*p*^ represents the unknown model parameters. The observation vector ***y*** is considered experimentally measurable, consistent with the system of ODEs, and subject to additive Gaussian noise.

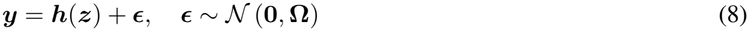

Here, the output function ***h*** is assumed to be linear and maps internal states to experimental observations. The noise vector ***ϵ*** follows a multivariate normal distribution with zero mean and measurement error covariance matrix **Ω**. Only the first moments (means) are observed. Initial mean values are model-specific, while initial variances and covariances are set to zero to reflect known deterministic initial states.

### 2.3 PINN estimation for moment-closure ordinary differential equations

A standard physics-informed neural network (PINN) [43, 44, 60] comprises input, hidden, and output layers. This study uses fully connected feed-forward neural networks (FNNs), consistent with the PINN methodology described in [61]. For the moment-closure ODEs in Eq. (6), let ***ψ*** denote the trainable weights and biases of the neural network, and ***θ*** represent the unknown parameters of the moment-closure ODEs. The network receives *t* as input and outputs the moment states 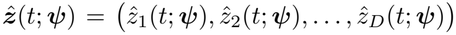, which include means, variances, and covariances, serving as a surrogate for the ODE solution *z* (*t*). The primary objective is to train the neural network to fit the available observations of ***y*** while ensuring consistency with the moment-closure ODEs in Eq. (6). In this setting, only a subset of moments, specifically the first moments (means), is observed. The neural network is not trained by directly regressing the moment equations; instead, it is constrained by a total loss function that combines a data-mismatch term for the observed means with an ODE residual term for the full moment system, including both first and second moments. For *m* = 1,…,*M* and *n* = 1,…,*N* ^data^, it is assumed that *M* observed mean components are available as measurements *y*_*m*_(*t*_*n*_) at time point *t*_*n*_. Since the first *S* entries of *z* correspond to the mean states, *s*_*m*_ ∈ {1,…, *S*} denotes the index of the moment state associated with the *m*-th observed output. Here, *M* ≤ *S* specifies the number of observed mean components used in the data loss. This approach adopts the framework outlined in [42] but omits input scaling layers, additional feature layers, and explicit auxiliary loss terms. Instead, we use a smooth output transformation to scale each network prediction to its characteristic physical magnitude. The approach also enforces the exact initial condition at *t* = 0 with a tanh(*t*) time gate function, keeps variances non-negative, and constrains covariance in coupled ODEs to remain within valid correlation limits. Each rate constant is constrained within its search bounds [*θ*_min,*j*_, *θ*_max,*j*_] by optimizing an unconstrained variable 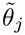 and mapping it to physical space using a sigmoid function: 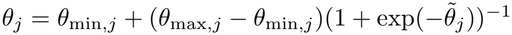. The total loss is formulated as a function of both ***ψ*** and ***θ***, and is expressed as follows:

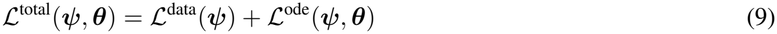

where

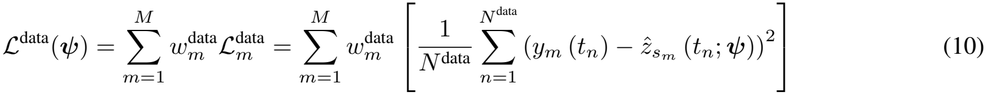

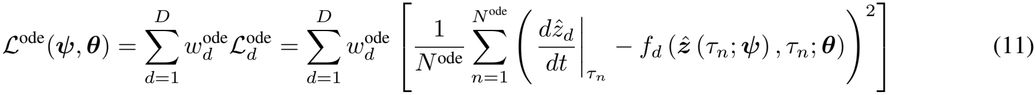

In Eq. (10), *L*^data^ denotes the supervised learning term, requiring agreement between the neural network prediction 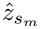 and the observed moments *y*_*m*_ (in our case, only the first moments). The term *ℒ*^ode^ in Eq. (11) is unsupervised and enforces the moment-closure ODE structure in Eq. (6) for all observed and unobserved moment states *d* = 1,…,*D* at the collocation points 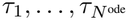 sampled throughout the training interval. Here, *f*_*d*_ represents the *d*-th component of the right-hand side of the moment-closure ODEs. The weight 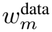 corresponds to the *m*-th observed mean component, while 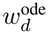 is assigned to the ODE residuals. Both weights are model-specific and are selected independently for each model to balance the *M* supervised data terms and the *D* ODE residual terms. The derivative 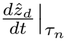 is computed analytically using automatic differentiation (AD) [61]. In the final step, gradient-based optimizers, particularly the Adam optimizer [62], minimize the loss function while simultaneously estimating the neural network weight parameters ***ψ*** and the unknown model parameters ***θ*** of the moment-closure ODEs. The minimization problem is formulated as follows:

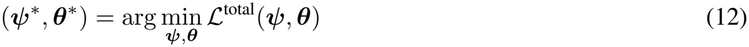

### 2.4 Practical identifiability analysis

A parameter is defined as practically identifiable if its estimated uncertainty is finite and remains reasonably constrained near the fitted solution. This analysis evaluates a posteriori local identifiability near the fitted parameter vector ***θ***^*^ using the Fisher information matrix (FIM) [49, 63]. In contrast to global structural identifiability, this diagnostic is local and dependent on the data, assessing whether parameter uncertainty remains finite and well constrained near ***θ***^*^. For the observable response ***g***(*t*; ***θ***) = ***h***(*z*(*t*; ***θ***)) from Eqs. (6) and (8), natural logarithm parameter coordinates ***η*** = ln ***θ*** are used to ensure sensitivities are dimensionless across parameters spanning several orders of magnitude. Assuming independent Gaussian measurement errors with diagonal covariance 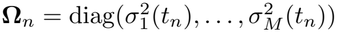 at observation times *t*_*n*_, the Gauss Newton FIM [64, 65] is given by

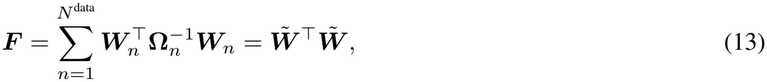

where ***W***_*n*_ represents the local log sensitivities at *t*_*n*_, and stacking all the observation times and observed outputs gives rise to the weighted log sensitivity matrix 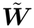 with entries

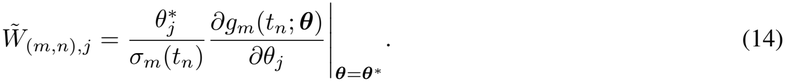

To ensure that the FIM remains well defined and comparable across all datasets, Eq. (14) is evaluated using a uniform 5% nominal relative measurement error scale with an additive floor, *σ*_*m*_(*t*_*n*_) = max(0.05 |*g*_*m*_(*t*_*n*_; ***θ***^*^)|, 0.05).

Direct inversion ***Q*** = ***F*** ^−1^ is numerically unstable for ill-conditioned biological models. Therefore, singular value decomposition (SVD) is used, 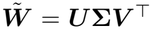, where the singular values satisfy *ρ*_1_ ≥ *ρ*_2_ ≥ ··· ≥ *ρ*_*p*_ ≥ 0. The log parameter covariance is then approximated using the Moore-Penrose pseudoinverse, omitting any singular values below the specified numerical tolerance [66–68]. If 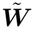 has full numerical rank (*ρ*_*p*_ *>* 0), this approach yields

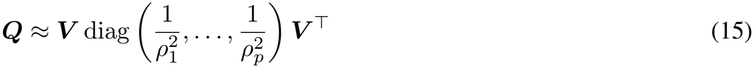

The correlation matrix ***R*** is defined such that each element *R*_*jl*_ represents the pairwise correlation between the *j*-th and *l*-th parameters as follows:

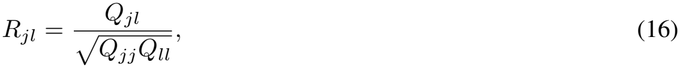

where |*R*_*jl*_| ≈ 1 indicates strong compensatory coupling, which may hinder the accurate estimation of parameters that lack individual identifiability.

As an additional screening step, the eigensystem of the FIM is analyzed to assess parameter sloppiness and to identify parameter combinations that are practically unidentifiable. Parameter sloppiness is evaluated by examining the FIM eigensystem ***F v***_*q*_ = *λ*_*q*_***v***_*q*_ (1 ≤ *q* ≤ *p*), where 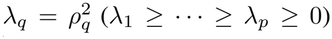 and ***v***_*q*_ is the corresponding unit eigenvector [47, 48]. Large eigenvalues indicate stiff, tightly constrained directions, whereas small eigenvalues indicate weakly constrained (sloppy) directions. Because raw FIM eigenvalues scale with sample size, models are compared on a common scale using the normalized spectrum of eigenvalues *λ*_*q*_*/λ*_1_. This spectrum is plotted against a conventional heuristic sloppiness benchmark of 10^−3^ [47, 69, 70]. However, sloppiness alone does not mathematically guarantee practical unidentifiability [51]. Therefore, this threshold serves only as an initial screening guide and not as a standalone criterion. If one or more normalized eigenvalues fall below 10^−3^, a follow-up weak eigenvector analysis is conducted [71] by plotting the component magnitudes |*v*_*jq*_|∈ [0, 1] across all estimated parameters *k*_1_,…, *k*_*p*_. Taking absolute values removes the arbitrary sign ambiguity of unit eigenvectors (±***v***_*q*_), while the signs of pairwise trade-offs remain directly visible in the correlation matrix ***R***.

#### Algorithm 1

PINN parameter estimation and moment trajectory inference

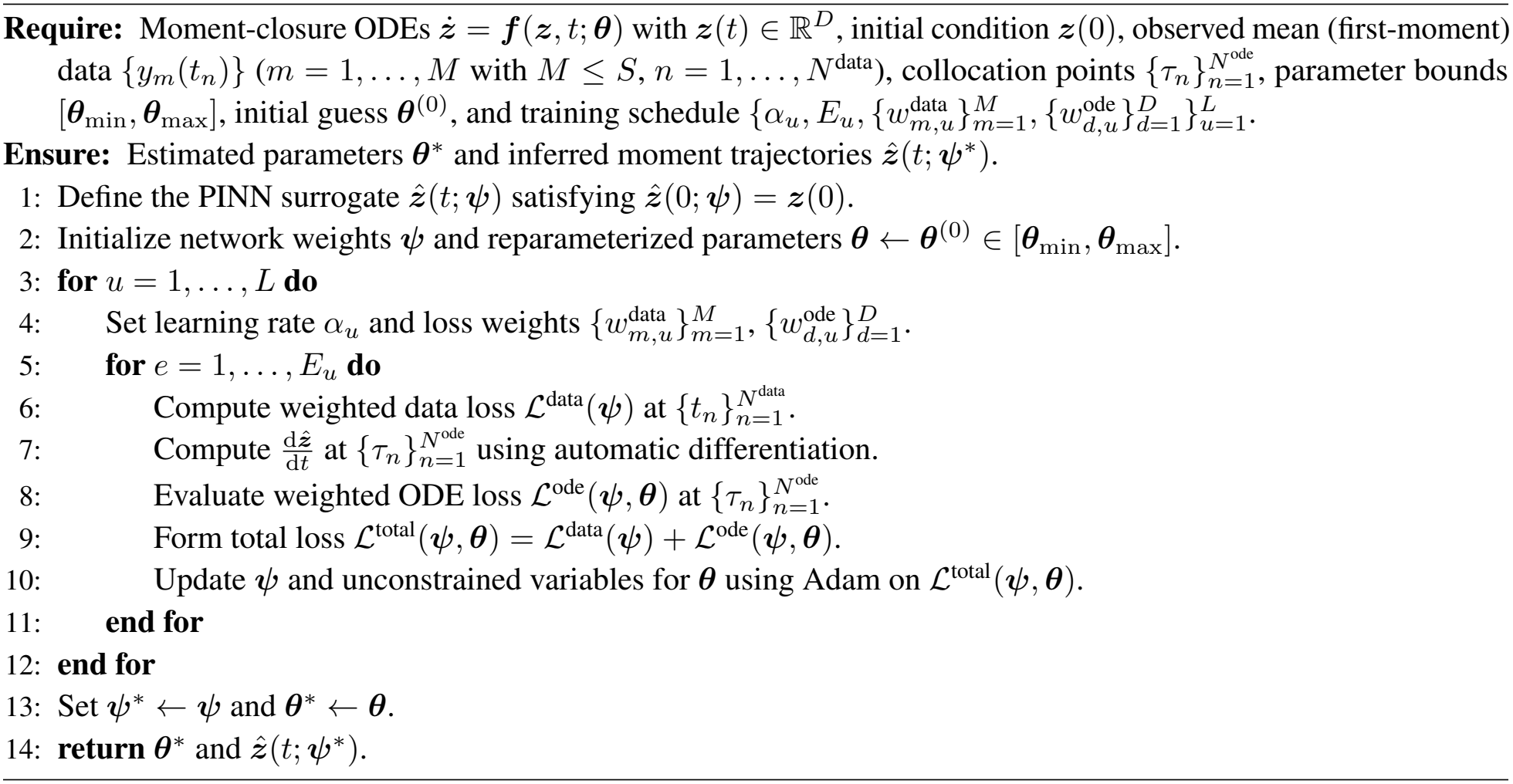

#### 2.4.1 Confidence interval estimation

Various methods [52] have been developed for estimating parameter confidence intervals. According to standard asymptotic Cramér Rao theory [52, 65], the standard deviation in local log coordinates of 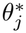 from Eq. (15) is

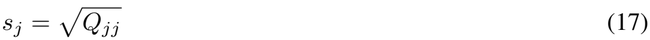

Transforming the symmetric log bounds back to the parameter space allows the use of these standard deviations to calculate 95% confidence intervals [65] for the parameter estimates, as shown below:

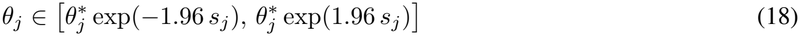

These intervals quantify local precision around ***θ***^*^ rather than ensuring coverage of the true generating parameters [45]. Eq. (14) scales each column of 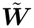 by the fitted value 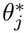. As a result, evaluating the local FIM at a biased or inflated estimate produces artificially narrow local confidence intervals. Therefore, confidence intervals should be interpreted in the context of empirical estimation error and the normalized FIM spectrum.

### 2.5 Computational setup

PINN estimation is performed in Python using the open-source module DeepXDE [72] with the PyTorch [73] backend. The width and depth of the neural network (NN), as detailed in Table 1, are selected based on the size of the system of equations and the complexity of the dynamics. The Swish(*x*) = *x/*(1 + exp(−*x*)) function [74] serves as the hidden-layer activation function in all test cases. During training, only mean data are provided, and the outputs represent all moment states (i.e., means, variances, and covariances). Variances and covariances are not inferred from direct measurements; rather, they are estimated indirectly by imposing constraints on the moment-closure ODEs through residual loss. Training is performed using a four-stage Adam optimizer. While some Adam hyperparameters remain at their library defaults, the learning rate is varied across stages. The learning rates for stages 1, 2, 3, and 4 are set to 10^−3^, 10^−4^, 10^−4^, and 10^−5^, respectively. In all experiments, stage 1 fits the neural network to the observed mean trajectories. In certain cases, the ODE residual terms are fully suppressed, allowing the networks to first learn the observed macroscopic behavior before the physical law is enforced. In stage 2, mechanistic constraints are strengthened while the learning rate is reduced. Stage 3 maintains constrained optimization to further refine parameter estimation and stabilize the estimated moment trajectories. Stage 4 performs final refinement with a lower learning rate. Across the four stages, Adam iteratively minimizes Eq. (12) using stage-specific learning rates and loss weights. The proposed framework involves several hyperparameters, some of which are listed in Table 1. The remaining hyperparameters, including the number of collocation points, loss weights, and residual scaling factors, are selected manually based on each model’s numerical scale and process stability, and are listed in the supplementary materials (Tables A3, B3, C3, and D1). We perform the practical identifiability analysis in Julia using the SciML ecosystem. Specifically, we use the SciMLSensitivity [75] and DifferentialEquations [76] packages to perform continuous forward sensitivity analysis of the moment-closure ODEs. Algorithm 1 presents the PINN parameter estimation and moment trajectory inference. Figure 1 provides an overview of the complete workflow, from input data through to confidence interval computation.

**Table 1:**
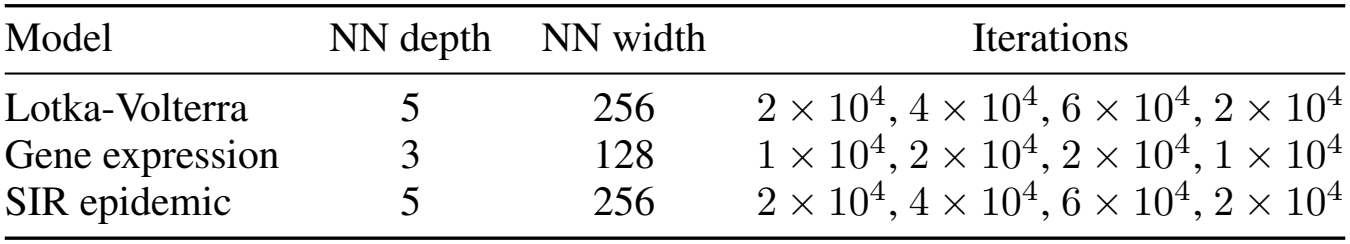
Neural network (NN) depth and width for different models. The first, second, third, and fourth numbers in the iterations column correspond to the first, second, third, and fourth training stages, respectively.

**Figure 1:**
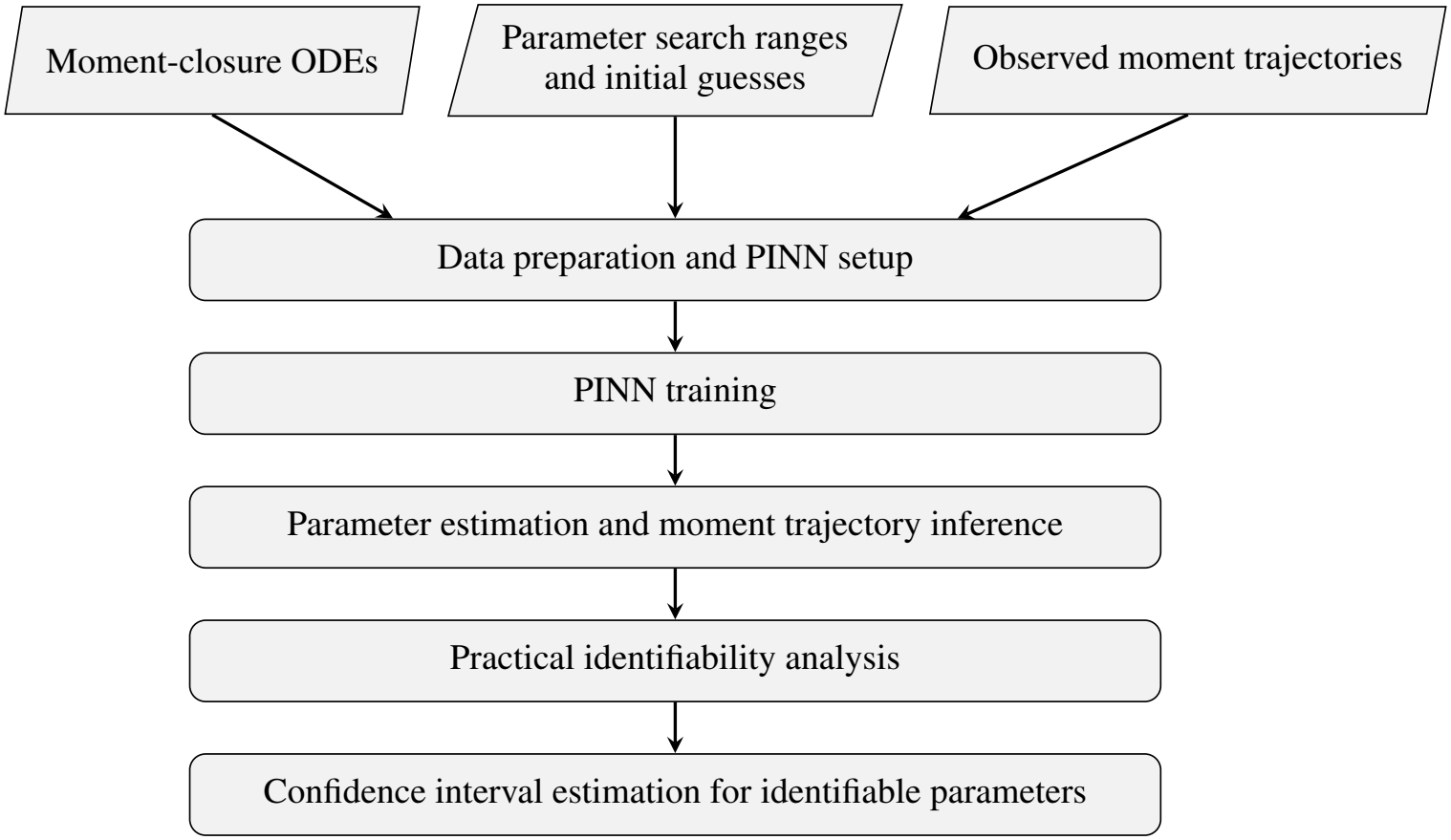
Workflow combining PINN parameter estimation and moment trajectory inference with local practical identifiability analysis for moment-closure ODE models.

## 3 Numerical results

### 3.1 Lotka-Volterra system

The first model considered is the Lotka-Volterra prey-predator system [77, 78], which describes the temporal dynamics of two species: prey *A* and predator *B*. The reaction channels and their associated propensities are provided in the supplementary materials (Table A1). The first reaction corresponds to prey reproduction, the second to predator reproduction, and the third to predator death. Parameter *k*_1_ represents the prey growth rate, *k*_2_ represents the interaction rate (which may refer to either the predator growth rate or the prey death rate), and *k*_3_ represents the predator death rate. Applying second-order moment approximations yields the system of moment ODEs for the Lotka-Volterra model in Eqs. (19)-(23).

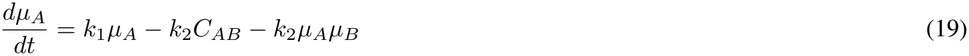

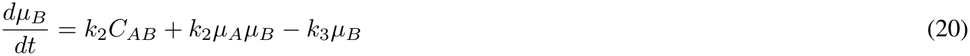

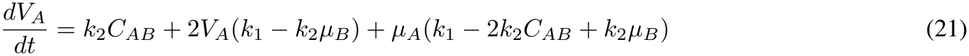

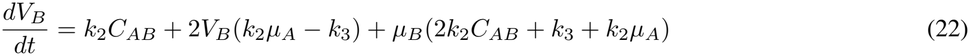

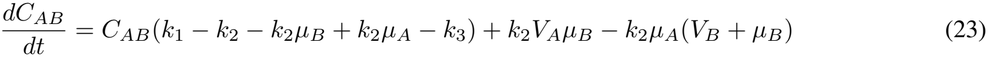

Here, *μ*_*A*_ and *μ*_*B*_ denote the first moments (means) of species *A* and *B*, respectively. *V*_*A*_ and *V*_*B*_ indicate the second moments (variances) of species *A* and *B*, respectively. *C*_*AB*_ denotes the covariance.

To evaluate the deep learning algorithm’s performance, we used only two observables, *μ*_*A*_ and *μ*_*B*_, as training data, and the governing moment-closure ODEs informed the neural network for the Lotka-Volterra system described in Eqs. (19)-(23). A total of 200 synthetic observations were generated by numerically integrating Eqs. (19)-(23) over the time interval [0, 40], using the true parameters *k*_1_ = 5.0 × 10^−1^, *k*_2_ = 2.5 × 10^−3^, and *k*_3_ = 3.0 × 10^−1^, with initial conditions *z*(0) = (71, 79, 0, 0, 0) [79]. Three distinct datasets were constructed for three experiments: a noiseless dataset (denoted *DS*_0%_), a noisy dataset generated by adding Gaussian noise with zero mean and 5% standard deviation (denoted *DS*_5%_), and a partial noisy dataset over the time interval [0, 20] (denoted *DS*_*partial*_). The objective is to estimate the parameters ***θ***^*^ = (*k*_1_, *k*_2_, *k*_3_) and infer the moment trajectories *z*(*t*) = (*μ*_*A*_, *μ*_*B*_, *V*_*A*_, *V*_*B*_, *C*_*AB*_). We used the same search range and initial guesses for all parameters across experiments, as detailed in the supplementary materials (Table A2). Since parameters cannot be negative, we set lower and upper bounds one order of magnitude below and above the true parameter values. This approach keeps the true parameters within the feasible region and expands the optimizer’s search space. Initial guesses were selected within the specified intervals but deliberately distant from the true values. This strategy evaluates whether the PINN can recover the parameters from the data and moment trajectories rather than relying on favorable initialization. As previously described, only the means *μ*_*A*_ and *μ*_*B*_ are directly observed and thus contribute to the supervised data loss. We treated the variances *V*_*A*_ and *V*_*B*_, along with the covariance *C*_*AB*_, as hidden or latent variables inferred through the ODE residual loss. We trained in four stages using the Adam optimizer, with learning rates decreasing at each stage. The learning rates, number of iterations, ODE weights 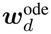, and data weights 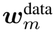 for all three Lotka-Volterra experiments are detailed in the supplementary materials (Table A3). In the *DS*_0%_ scenario, the initial stage used only the data loss, enabling the network to fit the observed mean trajectories. In subsequent stages, we introduced the ODE residual terms alongside reduced learning rates. For the *DS*_5%_ and *DS*_*partial*_ scenarios, the ODE residual terms were incorporated from the beginning, reducing overfitting to noisy data points and ensuring consistency between the inferred trajectories and the governing moment ODEs.

Figures 2, 3, and Figure A1 (supplementary materials) display the inferred trajectories (PINN estimates) for the *DS*_0%_, *DS*_5%_, and *DS*_*partial*_ cases. In the *DS*_0%_ scenario, the PINN estimates for both prey and predator trajectories closely correspond to the true moments throughout the entire time interval. The variance and covariance trajectories are also estimated with high accuracy using the moment-closure ODEs, even though these variables are not included in the data loss. As shown in the first row of Figure 2, the PINN estimates of *μ*_*A*_ and *μ*_*B*_ match the true moment solutions across the full time interval, reproducing both the amplitude and timing of oscillations. The second and third rows of Figure 2 show that the PINN estimates capture the sharp transient spike in *V*_*A*_, the multiscale variation in *V*_*B*_, and the structure of *C*_*AB*_, which reflects the overall phase structure of the predator-prey dynamics. For the *DS*_5%_ case, the PINN estimates capture the dominant oscillatory structure rather than overfitting individual noisy observations. This result is expected, as the ODE residual constrains the solution and discourages pointwise interpolation of noisy data. Figure 3 shows that the PINN estimates for the observed means *μ*_*A*_ and *μ*_*B*_ remain smooth and dynamically coherent, even with noisy training data. In the first row, the network prediction closely follows the scattered noisy observations while remaining nearly perfectly aligned with the true moments. The second and third rows show that the hidden moments *V*_*A*_, *V*_*B*_, and *C*_*AB*_ are more sensitive to measurement noise than the observed means. In the *DS*_*partial*_ scenario, illustrated in Figure A1 (supplementary materials), the network is trained exclusively on *DS*_5%_ mean trajectories over [0, 20], where the vertical bar denotes the training-data boundary. The PINN estimate is then used to forecast over the unobserved time interval (20, 40]. The predicted trajectories for *μ*_*A*_ and *μ*_*B*_ closely match the true moments across both the observed interval [0, 20] and the unobserved interval (20, 40], maintaining the oscillatory pattern. The trajectories for *V*_*A*_, *V*_*B*_, and *C*_*AB*_ remain consistent with the true moment solution throughout the entire time interval.

**Figure 2:**
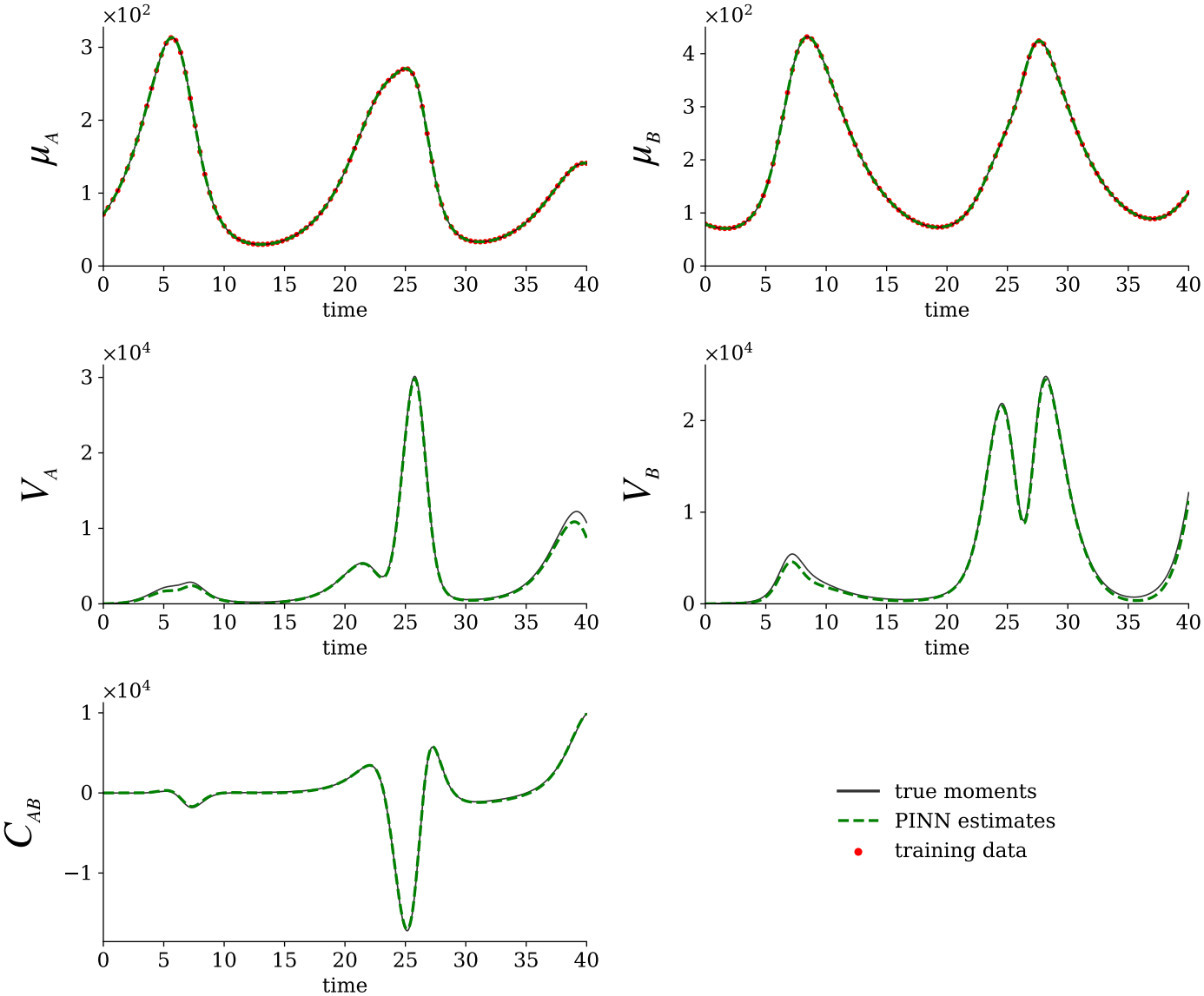
Inferred moment trajectories for the Lotka-Volterra system trained on *DS*_0%_.

**Figure 3:**
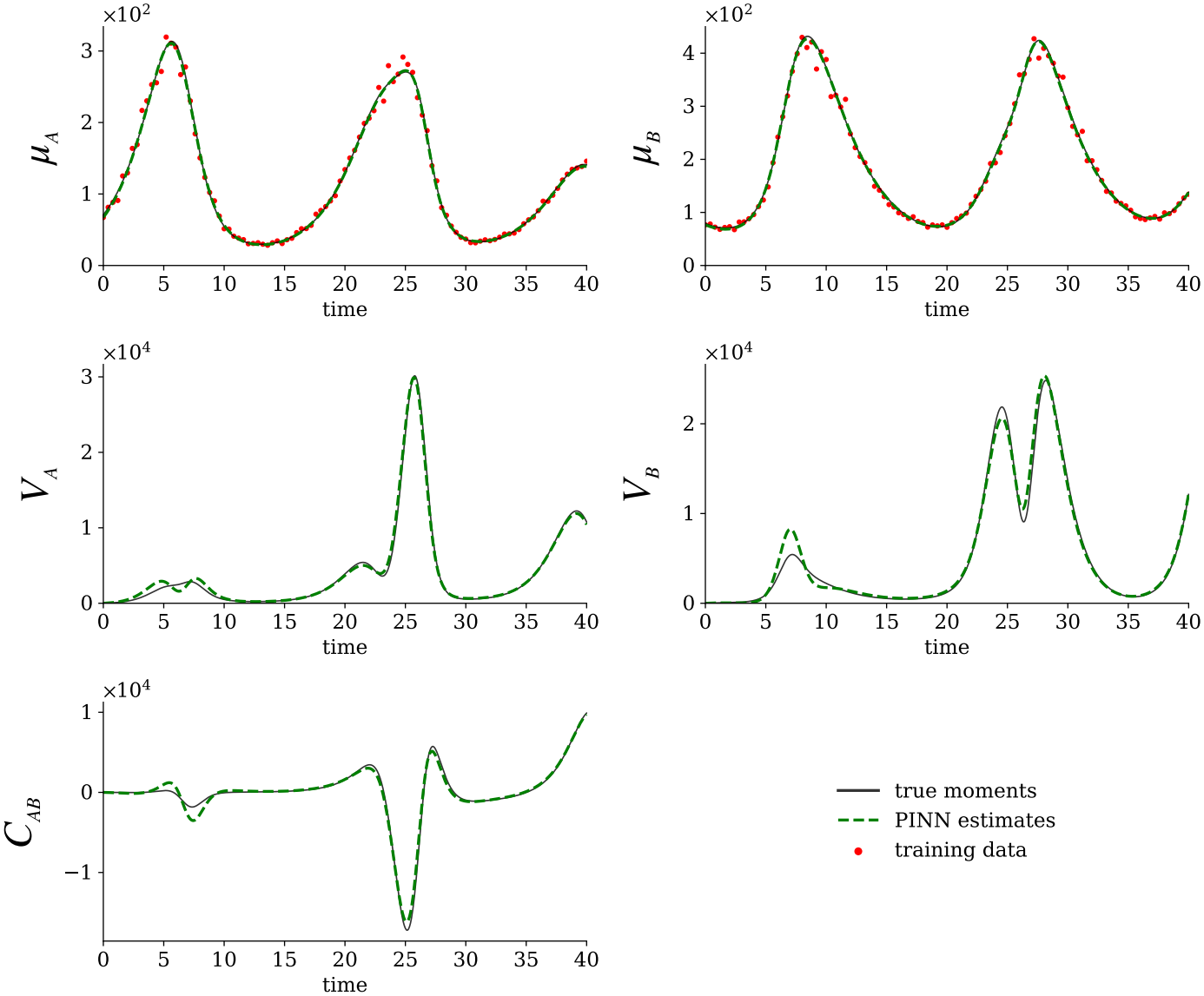
Inferred moment trajectories for the Lotka-Volterra system trained on *DS*_5%_.

Table 2 presents the parameter estimates. In the *DS*_0%_ scenario, all three parameters are recovered with relative errors below 0.2%. In the *DS*_5%_ and *DS*_*partial*_ scenarios, the errors increase slightly; however, the estimates remain close to the true values. The largest relative error is 1.1644% for *k*_2_ in the *DS*_*partial*_ case. Figure A2 (supplementary materials) shows that the estimated parameters converge to the true values and remain stable during the later stages of training. Since the learning rate, ODE weights, and data weights vary between stages, the total loss should be interpreted within each stage rather than across the entire training process. We assessed local practical identifiability of the estimated parameters in all three scenarios. We computed the weighted log-sensitivity matrix at the final parameter values (i.e., the values obtained from the fit) using the observed model outputs. We used the resulting FIM to calculate local standard deviations, parameter correlations, and weak eigenvector directions. As shown in Table 2, all local log standard deviations are small, with the largest being 3.317 × 10^−3^ for *k*_2_ in the *DS*_*partial*_ case. This confirms that the parameters are well constrained near their estimated values. Figure 4 and Figures A3 and A5 (supplementary materials) show that none of the three scenarios suffer from strong pairwise correlations. The *DS*_0%_ and *DS*_5%_ scenarios each display a moderate negative correlation between *k*_1_ and *k*_3_, while all other parameter pairs show only very weak correlations. The *DS*_*partial*_ scenario also shows only very weak pairwise correlations. Overall, these results suggest no compensatory trade-offs among *k*_1_, *k*_2_, and *k*_3_. The local 95% confidence intervals in Table 2 further show that all three parameters are tightly constrained near the fitted solutions. For both *DS*_0%_ and *DS*_5%_, each interval remains narrow around its corresponding estimate. In the *DS*_*partial*_ setting, the intervals widen modestly because fewer observation times constrain the inverse problem; however, all bounds remain finite and tight.

**Table 2:** True parameters and their corresponding estimated values for the Lotka-Volterra system. Standard deviations and 95% confidence intervals are calculated from Eqs. (17) and (18) in Section 2.4 using the FIM. The symbols ✓, * and ‡ in the identifiable column indicate that the corresponding parameter is identifiable using the proposed PINN method, FIM standard deviation analysis, and FIM eigensystem analysis, respectively.

| Parameter | True value | Dataset | Estimate | Relative error | Standard deviation | Identifiable | Confidence interval |
|---|---|---|---|---|---|---|---|
| *k*<sub>1</sub> | 5.0 × 10<sup>−1</sup> | *DS*<sub>0%</sub> | 4.99368 × 10<sup>−1</sup> | 0.1265% | 1.353 × 10<sup>−3</sup> | ✓ * ‡ | (4.98045 × 10<sup>−1</sup>, 5.00693 × 10<sup>−1</sup>) |
|  |  | *DS*<sub>5%</sub> | 5.01152 × 10<sup>−1</sup> | 0.2303% | 1.356 × 10<sup>−3</sup> | ✓ * ‡ | (4.99821 × 10<sup>−1</sup>, 5.02486 × 10<sup>−1</sup>) |
|  |  | *DS*<sub>*partial*</sub> | 5.03795 × 10<sup>−1</sup> | 0.7590% | 1.863 × 10<sup>−3</sup> | ✓ * ‡ | (5.01959 × 10<sup>−1</sup>, 5.05638 × 10<sup>−1</sup>) |
| *k*<sub>2</sub> | 2.5 × 10<sup>−3</sup> | *DS*<sub>0%</sub> | 2.49619 × 10<sup>−3</sup> | 0.1524% | 2.227 × 10<sup>−3</sup> | ✓ * ‡ | (2.48532 × 10<sup>−3</sup>, 2.50711 × 10<sup>−3</sup>) |
|  |  | *DS*<sub>5%</sub> | 2.51932 × 10<sup>−3</sup> | 0.7728% | 2.224 × 10<sup>−3</sup> | ✓ * ‡ | (2.50836 × 10<sup>−3</sup>, 2.53033 × 10<sup>−3</sup>) |
|  |  | *DS*<sub>*partial*</sub> | 2.52911 × 10<sup>−3</sup> | 1.1644% | 3.317 × 10<sup>−3</sup> | ✓ * ‡ | (2.51272 × 10<sup>−3</sup>, 2.54561 × 10<sup>−3</sup>) |
| *k*<sub>3</sub> | 3.0 × 10<sup>−1</sup> | *DS*<sub>0%</sub> | 2.99689 × 10<sup>−1</sup> | 0.1036% | 1.754 × 10<sup>−3</sup> | ✓ * ‡ | (2.98660 × 10<sup>−1</sup>, 3.00721 × 10<sup>−1</sup>) |
|  |  | *DS*<sub>5%</sub> | 3.00518 × 10<sup>−1</sup> | 0.1726% | 1.758 × 10<sup>−3</sup> | ✓ * ‡ | (2.99484 × 10<sup>−1</sup>, 3.01555 × 10<sup>−1</sup>) |
|  |  | *DS*<sub>*partial*</sub> | 2.98786 × 10<sup>−1</sup> | 0.4048% | 3.141 × 10<sup>−3</sup> | ✓ * ‡ | (2.96952 × 10<sup>−1</sup>, 3.00630 × 10<sup>−1</sup>) |

**Figure 4:**
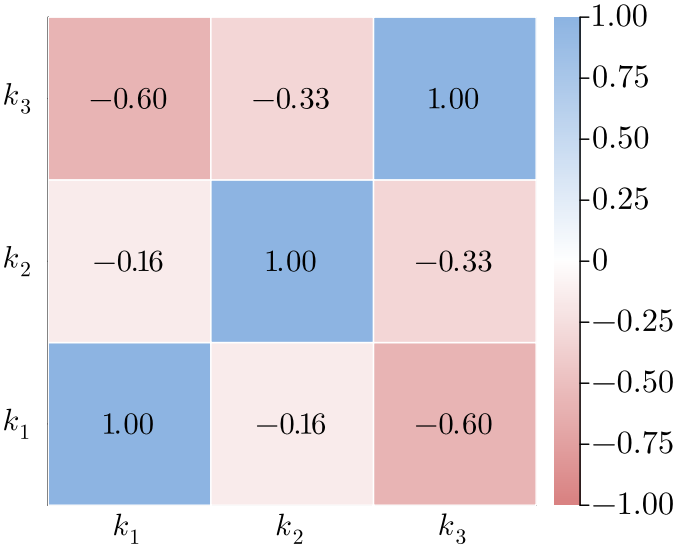
Parameter correlation matrix of the Lotka-Volterra system evaluated using parameters estimated from *DS*_0%_.

We examine the normalized eigenvalues *λ*_*q*_*/λ*_1_ of the log parameter FIM, ordered as *λ*_1_ ≥ *λ*_2_ ≥ *λ*_3_. In all three Lotka-Volterra experiments, each normalized eigenvalue exceeds the 10^−3^ heuristic sloppiness benchmark as shown in Figures 5 and A4, A6 (supplementary materials). Since all eigenvalues are tightly clustered above 10^−3^, no sloppy or near-null eigendirection appears, so we do not show a secondary weak eigenvector bar plot here. In Table 2, ‡denotes that the parameter does not dominate any weak eigendirection below the normalized FIM benchmark. Overall, the low relative errors, low local standard deviations, narrow confidence intervals, weak to moderate correlations, and compact normalized FIM spectra all indicate that *k*_1_, *k*_2_, and *k*_3_ are locally practically identifiable in all three data settings considered.

**Figure 5:**
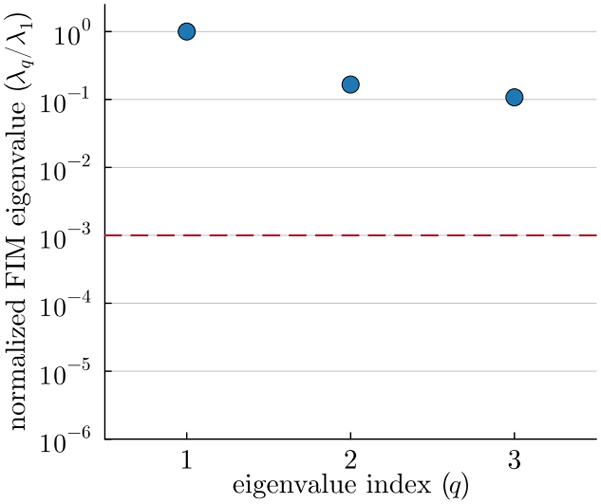
Normalized FIM eigenvalues for the Lotka-Volterra system evaluated at parameters estimated from *DS*_0%_. The dashed line indicates the 10^−3^ sloppiness threshold.

### 3.2 Gene expression network

The gene expression network [80] is known as the general transcription-translation model. Messenger RNA (mRNA, represented as *R*) is produced by a gene, and these mRNA molecules catalytically generate protein molecules (represented as *P*). Both types of molecules can spontaneously degrade. Parameter *k*_1_ denotes the transcription rate, *k*_2_ the translation rate, *k*_3_ the mRNA degradation rate, and *k*_4_ the protein degradation rate. This two-species network comprises four reactions outlined in the supplementary materials (Table B1). Using second-order moment approximations, we derive the system of five Eqs. (24)-(28) given as

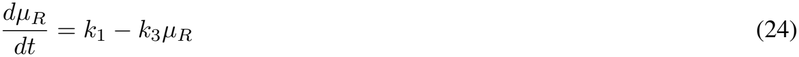

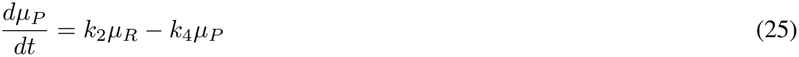

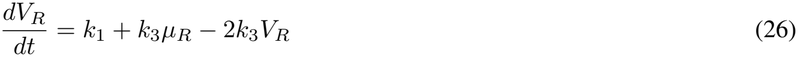

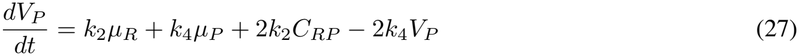

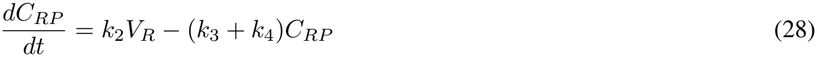

where *μ*_*R*_ and *μ*_*P*_ denote the first moments (means) of species *R* and *P*, respectively. *V*_*R*_ and *V*_*P*_ represent the second moments (variances) of species *R* and *P*. *C*_*RP*_ denotes the covariance between *R* and *P*. Here, we used only two measurements, *μ*_*R*_ and *μ*_*P*_, as training data, and the moment-closure ODEs guided the neural network for the gene expression network described in Eqs. (24)-(28). A total of 60 synthetic observation points were generated by numerically solving Eqs. (24)-(28) over the interval [0, 20], using the true parameters *k*_1_ = 5.0 × 10^1^, *k*_2_ = 4.0, *k*_3_ = 5.0 × 10^−1^, and *k*_4_ = 2.0 × 10^−1^, with initial conditions *z*(0) = (0, 0, 0, 0, 0) [80]. Three distinct datasets were generated for the three experiments: a noiseless dataset (denoted *DS*_0%_), a noisy dataset produced by adding Gaussian noise with zero mean and 5% standard deviation (denoted *DS*_5%_), and a partial noisy dataset restricted to the time interval [0, 10] (denoted *DS*_*partial*_). The objective is to estimate the parameters *k*_1_, *k*_2_, *k*_3_, and *k*_4_ and to infer the moment dynamics *z*(*t*) = (*μ*_*R*_, *μ*_*P*_, *V*_*R*_, *V*_*P*_, *C*_*RP*_). Table B2 in the supplementary materials presents the search ranges and initial parameter guesses, whereas Table B3 details the learning rates, iteration counts, ODE weights, and data weights.

In the *DS*_0%_ scenario, the inferred RNA mean *μ*_*R*_ and protein mean *μ*_*P*_ trajectories closely match the true moment trajectories across the entire time interval, as shown in Figure 6. The hidden variances *V*_*R*_, *V*_*P*_, and covariance *C*_*RP*_ trajectories are also recovered through the moment-closure equations, even though they are not included in the data loss. In the *DS*_5%_ scenario, Figure 7 indicates that the inferred mean trajectories capture the dominant trajectories rather than tracking individual noisy observations. The inferred variance and covariance trajectories remain very close to the true moment trajectories. In the *DS*_*partial*_ scenario, the network is trained on noisy observations over the interval [0, 10] (Figure B1 of the supplementary materials), which represents the extent of the training data, and the inferred trajectories are subsequently extrapolated beyond this interval. Figure B2 (supplementary materials) shows that the estimated parameters converge to stable values during training across all three data cases. Convergence is particularly tight in the *DS*_0%_ case. The *DS*_5%_ and *DS*_*partial*_ cases show slight deviations, as expected, since the training data include measurement noise and, in the partial case, represent only the initial segment of the time interval.

**Figure 6:**
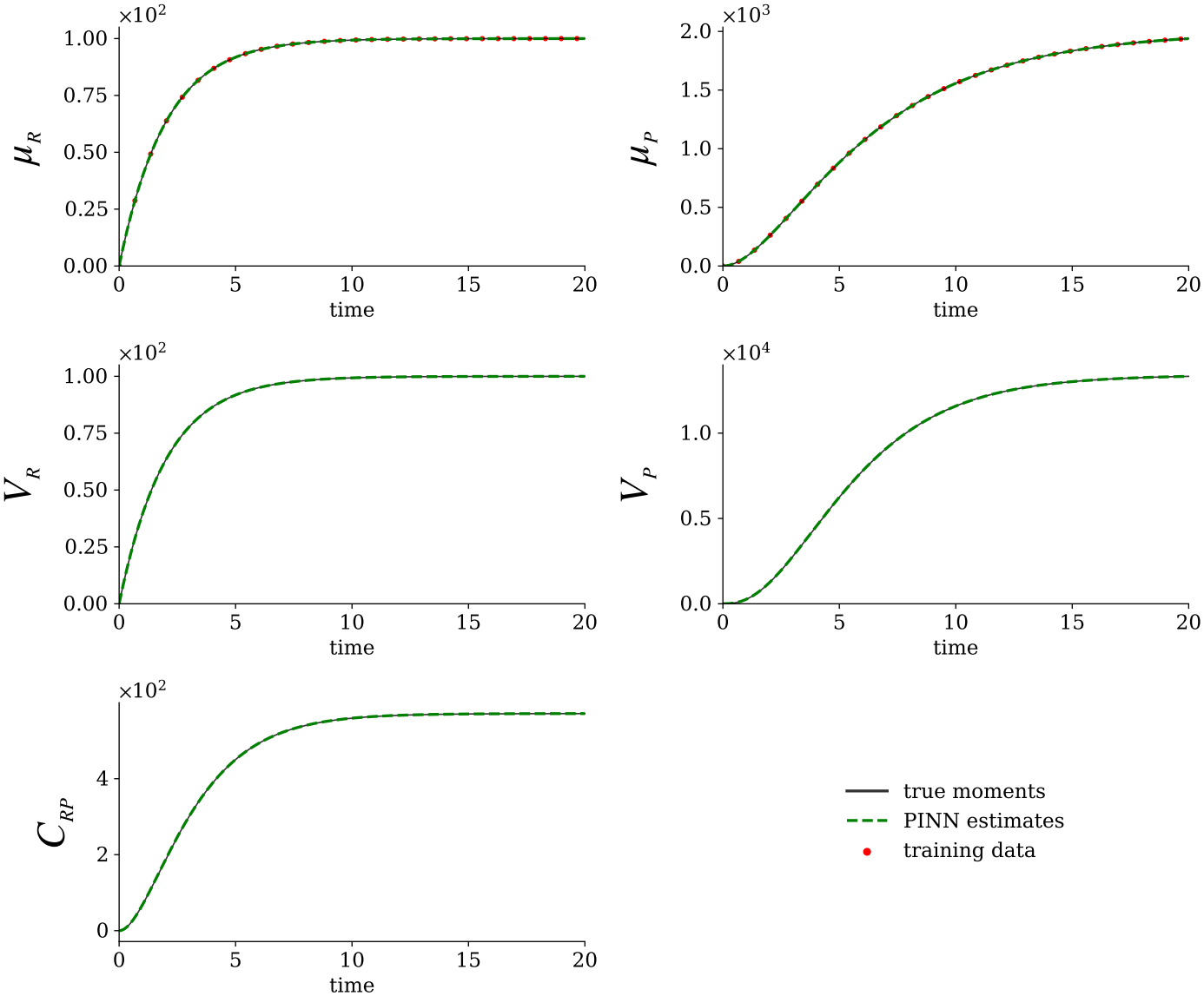
Inferred moment trajectories for the gene expression network trained on *DS*_0%_.

**Figure 7:**
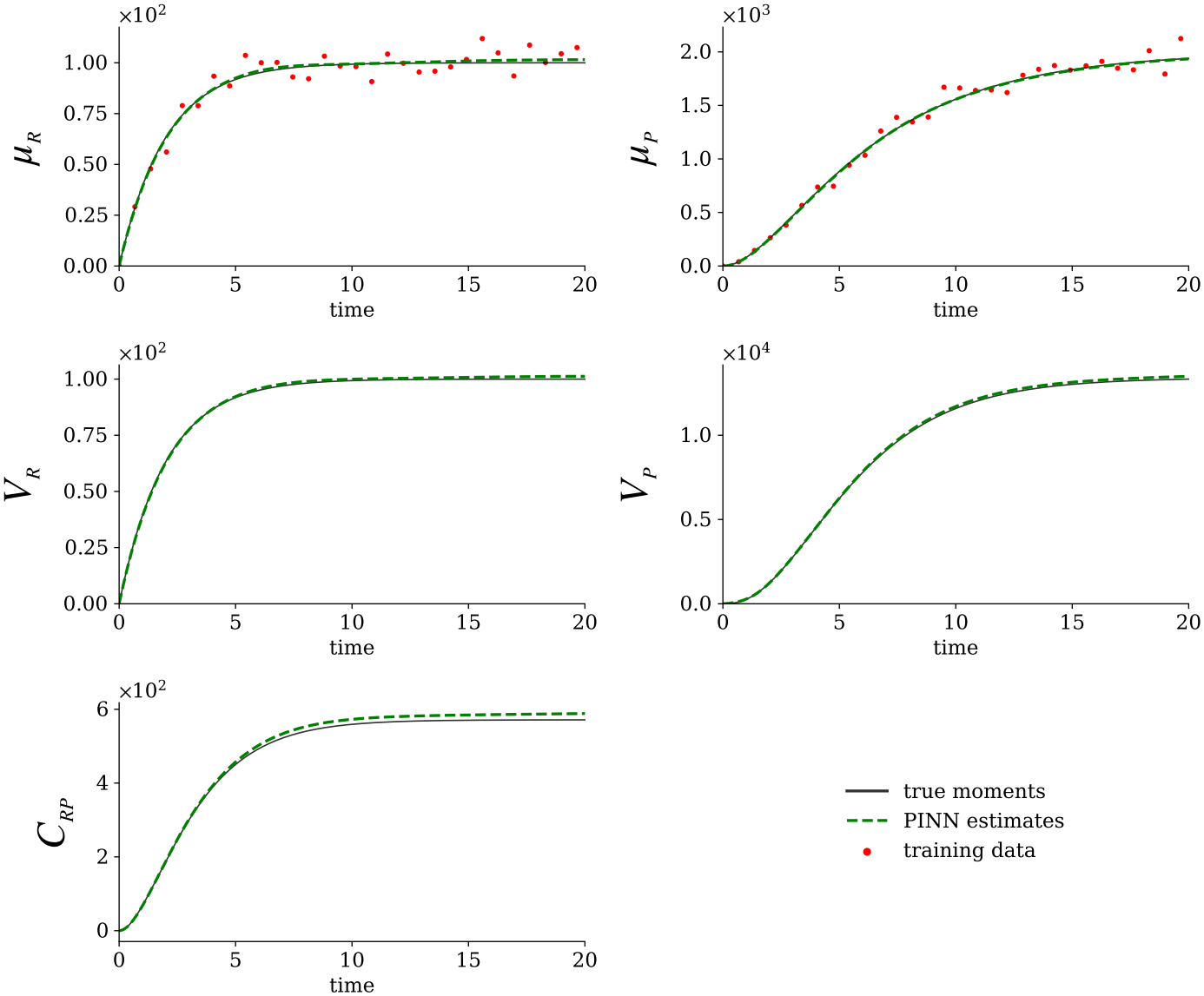
Inferred moment trajectories for the gene expression network trained on *DS*_5%_.

Table 3 shows the final parameter estimates. All four parameters are recovered with high accuracy in the *DS*_0%_ scenario, with relative errors of 0.0004% (*k*_1_), 0.0137% (*k*_2_), 0.0009% (*k*_3_), and 0.0244% (*k*_4_). In the *DS*_5%_ case, the estimates remain stable, with the maximum relative error being 2.7074% for *k*_3_. In the *DS*_*partial*_ case, the largest relative error is 6.5277% for *k*_4_, as expected given the shorter observation available to constrain the slower protein degradation rate. Table 3 indicates that the standard deviations remain low across all settings. The highest deviation, 7.42 × 10^−2^ for *k*_4_, is observed for *DS*_*partial*_. The correlation matrix in Figure 8 shows some stronger parameter coupling, with the highest correlation between *k*_1_ and *k*_3_ being 0.960. Figures B3 and B5 (supplementary materials) show similar correlation patterns, but no parameter coupling has correlation values of ±1.

**Table 3:** True parameters and their corresponding estimated values for the gene expression network. Standard deviations and 95% confidence intervals are calculated from Eqs. (17) and (18) in Section 2.4 using the FIM. The symbols ✓, * and ‡ in the identifiable column indicate that the corresponding parameter is identifiable using the proposed PINN method, FIM standard deviation analysis, and FIM eigensystem analysis, respectively.

| Parameter | True value | Dataset | Estimate | Relative error | Standard deviation | Identifiable | Confidence interval |
|---|---|---|---|---|---|---|---|
| *k*<sub>1</sub> | 5.0 × 10<sup>1</sup> | *DS*<sub>0%</sub> | 5.0000219 × 10<sup>1</sup> | 0.0004% | 2.3346 × 10<sup>−2</sup> | ✓ * ‡ | (4.7763885 × 10<sup>1</sup>, 5.2341260 × 10<sup>1</sup>) |
|  |  | *DS*<sub>5%</sub> | 4.9131242 × 10<sup>1</sup> | 1.7375% | 2.3107 × 10<sup>−2</sup> | ✓ * ‡ | (4.6955696 × 10<sup>1</sup>, 5.1407584 × 10<sup>1</sup>) |
|  |  | *DS*<sub>*partial*</sub> | 4.9600901 × 10<sup>1</sup> | 0.7982% | 2.5961 × 10<sup>−2</sup> | ✓ * ‡ | (4.7140157 × 10<sup>1</sup>, 5.2190098 × 10<sup>1</sup>) |
| *k*<sub>2</sub> | 4.0 × 10<sup>0</sup> | *DS*<sub>0%</sub> | 4.000549 × 10<sup>0</sup> | 0.0137% | 2.3424 × 10<sup>−2</sup> | ✓ * ‡ | (3.821033 × 10<sup>0</sup>, 4.188499 × 10<sup>0</sup>) |
|  |  | *DS*<sub>5%</sub> | 4.010853 × 10<sup>0</sup> | 0.2713% | 2.3505 × 10<sup>−2</sup> | ✓ * ‡ | (3.830264 × 10<sup>0</sup>, 4.199956 × 10<sup>0</sup>) |
|  |  | *DS*<sub>*partial*</sub> | 3.845599 × 10<sup>0</sup> | 3.8600% | 2.9709 × 10<sup>−2</sup> | ✓ * ‡ | (3.628063 × 10<sup>0</sup>, 4.076178 × 10<sup>0</sup>) |
| *k*<sub>3</sub> | 5.0 × 10<sup>−1</sup> | *DS*<sub>0%</sub> | 5.00005 × 10<sup>−1</sup> | 0.0009% | 2.6567 × 10<sup>−2</sup> | ✓ * ‡ | (4.74635 × 10<sup>−1</sup>, 5.26730 × 10<sup>−1</sup>) |
|  |  | *DS*<sub>5%</sub> | 4.86463 × 10<sup>−1</sup> | 2.7074% | 2.6415 × 10<sup>−2</sup> | ✓ * ‡ | (4.61918 × 10<sup>−1</sup>, 5.12312 × 10<sup>−1</sup>) |
|  |  | *DS*<sub>*partial*</sub> | 4.91481 × 10<sup>−1</sup> | 1.7037% | 3.5364 × 10<sup>−2</sup> | ✓ * ‡ | (4.58569 × 10<sup>−1</sup>, 5.26757 × 10<sup>−1</sup>) |
| *k*<sub>4</sub> | 2.0 × 10<sup>−1</sup> | *DS*<sub>0%</sub> | 2.00049 × 10<sup>−1</sup> | 0.0244% | 3.5160 × 10<sup>−2</sup> | ✓ * ‡ | (1.86727 × 10<sup>−1</sup>, 2.14321 × 10<sup>−1</sup>) |
|  |  | *DS*<sub>5%</sub> | 2.03189 × 10<sup>−1</sup> | 1.5947% | 3.5112 × 10<sup>−2</sup> | ✓ * ‡ | (1.89676 × 10<sup>−1</sup>, 2.17665 × 10<sup>−1</sup>) |
|  |  | *DS*<sub>*partial*</sub> | 1.86945 × 10<sup>−1</sup> | 6.5277% | 7.4158 × 10<sup>−2</sup> | ✓ * ‡ | (1.61655 × 10<sup>−1</sup>, 2.16191 × 10<sup>−1</sup>) |

**Figure 8:**
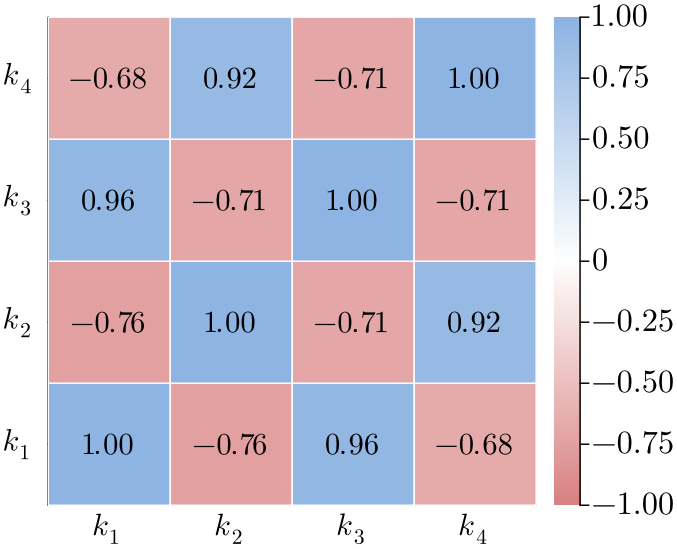
Parameter correlation matrix of the gene expression network evaluated using parameters estimated from *DS*_0%_.

Figure 9 presents the normalized FIM eigenvalues, which, when ordered in descending magnitude (*λ*_1_ ≥ *λ*_2_ ≥ *λ*_3_ ≥ *λ*_4_), all remain strictly above the 10^−3^ heuristic sloppiness benchmark. A similar pattern is observed for *DS*_5%_ and *DS*_*partial*_, as shown in Figures B4 and B6 (supplementary materials). These results support the local practical identifiability of *k*_1_, *k*_2_, *k*_3_, and *k*_4_. Additionally, the 95% confidence intervals in Table 3 remain finite and include the true generating value for all four parameters across all three datasets.

**Figure 9:**
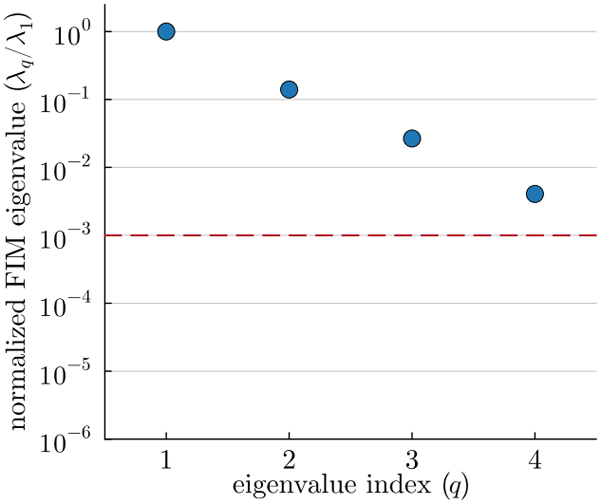
Normalized FIM eigenvalues of the gene expression network evaluated using parameters estimated from *DS*_0%_. The dashed line indicates the 10^−3^ sloppiness threshold.

### 3.3 SIR epidemic model

We consider a three-species SIR epidemic model [81] with periodic rate reactions involving susceptible (S), infected (I), and recovered (R) populations. The reaction channels are detailed in the supplementary materials (Table C1). The interaction between the susceptible and infected populations is modeled using a periodic, continuous, time-varying contact rate *β*(*t*) = *k*_1_(1 + 0.6 sin(*πt/*3)). Here, the periodic forcing term is known, and *k*_1_ is the unknown baseline transmission rate parameter. The parameter *k*_2_ denotes the recovery rate, indicating the speed at which an infected individual recovers. The immunity loss rate *k*_3_ governs the transition from recovered to susceptible. The parameter *k*_4_ represents the mortality rate for susceptible individuals. The total mortality rate for infected individuals, *k*_5_, is the sum of natural deaths and disease-related fatalities. The mortality rate for recovered individuals is denoted by *k*_6_. Using second-order moment approximations, the moment ODEs are provided in Eqs. (29)–(37) as follows:

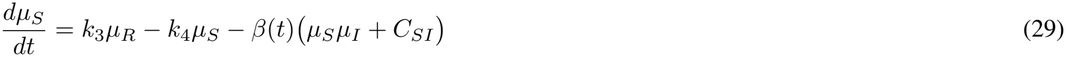

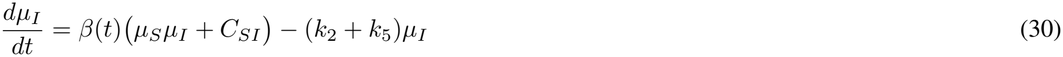

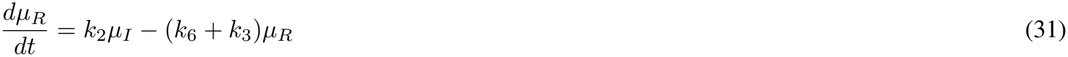

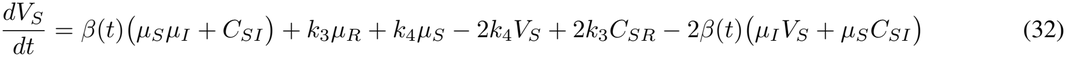

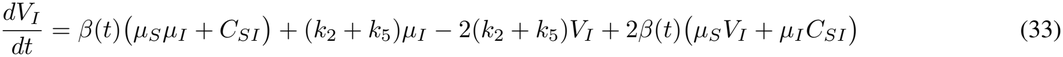

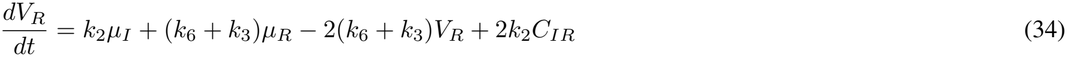

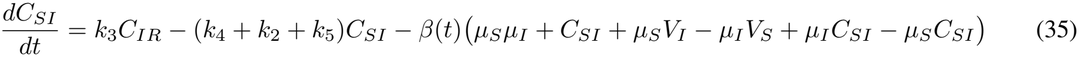

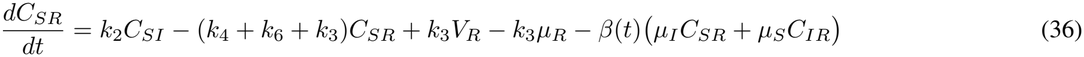

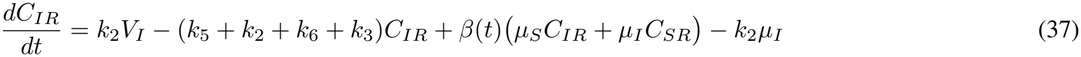

Here, *μ*_*S*_, *μ*_*I*_, and *μ*_*R*_ denote the first moments (means) of species *S, I*, and *R*, respectively. The terms *V*_*S*_, *V*_*I*_, and *V*_*R*_ represent their second moments (variances), while *C*_*SI*_, *C*_*SR*_, and *C*_*IR*_ correspond to the covariances.

In the SIR model, we used three measurements, *μ*_*S*_, *μ*_*I*_, and *μ*_*R*_, as training data, and the moment-closure ODEs guided the neural network for the SIR epidemic model described in Eqs. (29)-(37). A total of 200 synthetic observation points were generated by numerically solving Eqs. (29)-(37) over the interval [0, 25], using the true parameters *k*_1_ = 3.0 × 10^−3^, *k*_2_ = 2.0 × 10^−2^, *k*_3_ = 7.0 × 10^−3^, *k*_4_ = 2.0 × 10^−3^, *k*_5_ = 5.0 × 10^−2^, and *k*_6_ = 2.0 × 10^−3^, with initial conditions *z*(0) = (200, 10, 0, 0, 0, 0, 0, 0, 0). This configuration represents an initial population of 200 susceptible individuals, 10 infected individuals, and no recovered individuals, with all initial variances and covariances set to zero. Three synthetic datasets were prepared for the experiments: a noiseless dataset (denoted *DS*_0%_), a noisy dataset generated by adding Gaussian noise with zero mean and 5% standard deviation (denoted *DS*_5%_), and a noisy dataset in which the parameters *k*_3_ and *k*_6_ are fixed at their true values (denoted 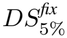). The aim is to estimate the parameters *k*_1_, *k*_2_, *k*_3_, *k*_4_, *k*_5_, and *k*_6_ (except in the 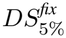 case, where only *k*_1_, *k*_2_, *k*_4_, and *k*_5_ are estimated) and to infer the moment dynamics *z*(*t*) = (*μ*_*S*_, *μ*_*I*_, *μ*_*R*_, *V*_*S*_, *V*_*I*_, *V*_*R*_, *C*_*SI*_, *C*_*SR*_, *C*_*IR*_). Table C2 (supplementary materials) provides the search ranges and initial parameter guesses, while Table C3 (supplementary materials) presents the learning rates, iteration counts, ODE weights, and data weights.

Figure 10 presents the results for the *DS*_0%_ case. The first row shows that the observed means *μ*_*S*_, *μ*_*I*_, and *μ*_*R*_ are inferred accurately. The mean susceptible population declines rapidly from its initial value to zero. The mean infected population initially increases, reaches a distinct peak, and then decreases. The mean recovered population increases monotonically until reaching its final height. The second and third rows of Figure 10 indicate that the hidden variances *V*_*S*_, *V*_*I*_, *V*_*R*_ and the covariances *C*_*SI*_, *C*_*SR*_, *C*_*IR*_ are all recovered with reasonable accuracy, although minor amplitude discrepancies persist. However, a well-inferred trajectory does not guarantee that all individual parameters are well identified. Certain parameters may compensate for each other within the coupled moment dynamics, allowing the model to reproduce state trajectories accurately even if several rate constants are not individually identifiable. In the *DS*_5%_ case shown in Figure 11, the inferred mean trajectories remain smooth and closely follow the true moment ODEs despite noisy observations. This pattern is also observed in the 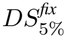 case (Figure C1 in the supplementary materials). While the observed mean trajectories fit well, the hidden second-order moments continue to show visible deviations from the true moment solution. Figure C2 (supplementary materials) presents parameter convergence across the three data settings. The parameters *k*_1_, *k*_2_, and *k*_5_ converge to their true values in the *DS*_0%_ and *DS*_5%_ experiments. In contrast, *k*_3_, *k*_4_, and *k*_6_ do not converge to their true values. In the 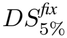 scenario, *k*_3_ and *k*_6_ are held fixed; however, *k*_4_ does not converge, while *k*_1_, *k*_2_, and *k*_5_ converge to their true values.

**Figure 10:**
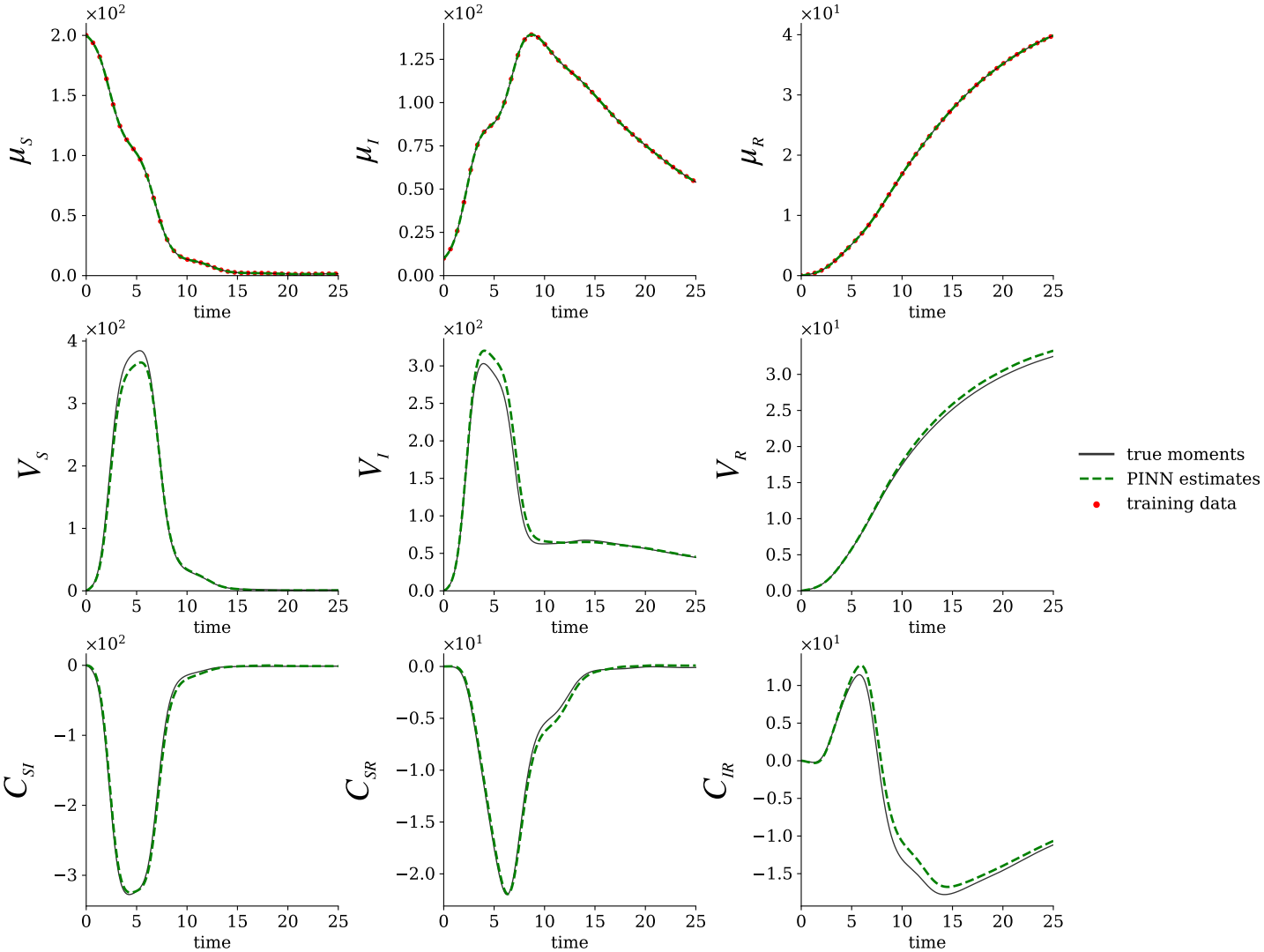
Inferred moment trajectories for the SIR epidemic model trained on *DS*_0%_.

**Figure 11:**
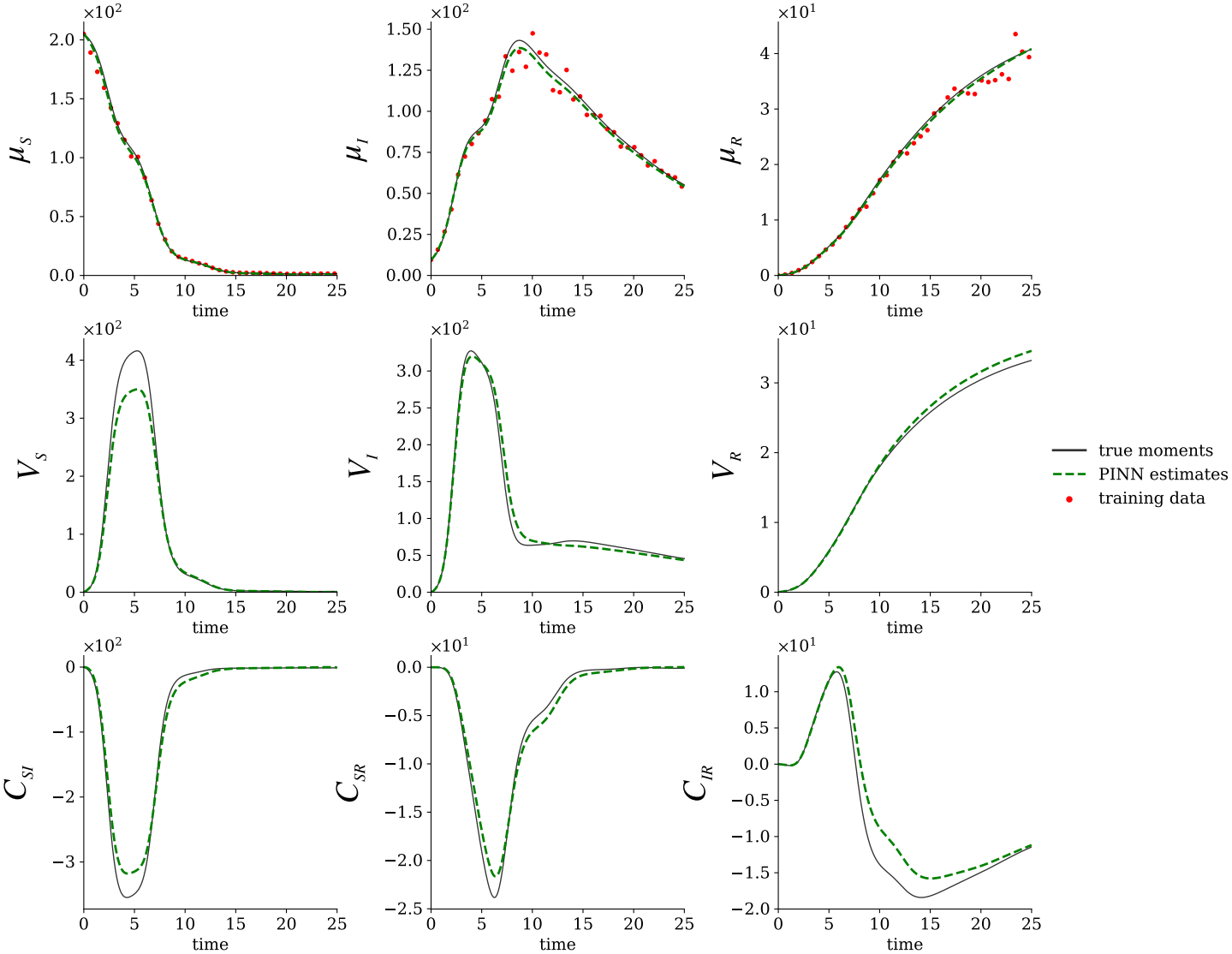
Inferred moment trajectories for the SIR epidemic model trained on *DS*_5%_.

Table 4 presents the estimated parameter values for all three data cases. In the *DS*_0%_ case, *k*_1_, *k*_2_, and *k*_5_ are estimated reliably with low relative errors. Similar results are observed for *DS*_5%_ and 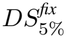 regarding *k*_1_, *k*_2_, and *k*_5_. In contrast, *k*_3_, *k*_4_, and *k*_6_ are estimated with high relative errors, indicating poor reliability. Even in the 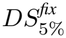 case, where *k*_3_ and *k*_6_ were fixed, *k*_4_ remains inaccurately estimated, with a 620.5108% relative error. Figure 12 presents the pairwise correlations for the *DS*_0%_ setting. The strongest correlation occurs between *k*_4_ and *k*_5_ (−0.853), and between *k*_2_ and *k*_6_ (0.786). In the *DS*_5%_ case (Figure C3 in the supplementary materials), the highest correlation remains between *k*_4_ and *k*_5_ (−0.854). For the 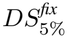 scenario (Figure C5 in the supplementary materials), fixing *k*_3_ and *k*_6_ removes the *k*_2_ and *k*_6_ trade-off, while the strong coupling between *k*_4_ and *k*_5_ persists with a correlation of −0.860.

**Table 4:** True parameters and their corresponding estimated values for the SIR epidemic model. Standard deviations and 95% confidence intervals are calculated from Eqs. (17) and (18) in Section 2.4 using the FIM. The symbols ✓, * and ‡ in the identifiable column indicate that the corresponding parameter is identifiable using the proposed PINN method, FIM standard deviation analysis, and FIM eigensystem analysis, respectively.

| Parameter | True value | Dataset | Estimate | Relative error | Standard deviation | Identifiable | Confidence interval |
|---|---|---|---|---|---|---|---|
| *k*<sub>1</sub> | 3.0 × 10<sup>−3</sup> | *DS*<sub>0%</sub> | 2.956 × 10<sup>−3</sup> | 1.4568% | 1.208 × 10<sup>−3</sup> | ✓ * ‡ | (2.949 × 10<sup>−3</sup>, 2.963 × 10<sup>−3</sup>) |
|  |  | *DS*<sub>5%</sub> | 2.925 × 10<sup>−3</sup> | 2.5118% | 1.276 × 10<sup>−3</sup> | ✓ * ‡ | (2.917 × 10<sup>−3</sup>, 2.932 × 10<sup>−3</sup>) |
|  |  | *DS*<sub>5%</sub><sup>*fix*</sup> | 2.931 × 10<sup>−3</sup> | 2.2927% | 1.252 × 10<sup>−3</sup> | ✓ * ‡ | (2.924 × 10<sup>−3</sup>, 2.938 × 10<sup>−3</sup>) |
| *k*<sub>2</sub> | 2.0 × 10<sup>−2</sup> | *DS*<sub>0%</sub> | 1.9994 × 10<sup>−2</sup> | 0.0304% | 6.487 × 10<sup>−3</sup> | ✓ * ‡ | (1.9741 × 10<sup>−2</sup>, 2.0250 × 10<sup>−2</sup>) |
|  |  | *DS*<sub>5%</sub> | 1.9795 × 10<sup>−2</sup> | 1.0263% | 6.510 × 10<sup>−3</sup> | ✓ * ‡ | (1.9544 × 10<sup>−2</sup>, 2.0049 × 10<sup>−2</sup>) |
|  |  | *DS*<sub>5%</sub><sup>*fix*</sup> | 2.0325 × 10<sup>−2</sup> | 1.6258% | 3.990 × 10<sup>−3</sup> | ✓ * ‡ | (2.0167 × 10<sup>−2</sup>, 2.0485 × 10<sup>−2</sup>) |
| *k*<sub>3</sub> | 7.0 × 10<sup>−3</sup> | *DS*<sub>0%</sub> | 7.46 × 10<sup>−4</sup> | 89.3441% | 8.3013 × 10<sup>−2</sup> |  | ——— |
|  |  | *DS*<sub>5%</sub> | 2.203 × 10<sup>−3</sup> | 68.5226% | 3.0964 × 10<sup>−2</sup> |  | ——— |
|  |  | *DS*<sub>5%</sub><sup>*fix*</sup> | ——— | ——— | ——— |  | ——— |
| *k*<sub>4</sub> | 2.0 × 10<sup>−3</sup> | *DS*<sub>0%</sub> | 6.602 × 10<sup>−3</sup> | 230.0975% | 1.53098 × 10<sup>−1</sup> |  | ——— |
|  |  | *DS*<sub>5%</sub> | 1.4489 × 10<sup>−2</sup> | 624.4375% | 6.9309 × 10<sup>−2</sup> |  | ——— |
|  |  | *DS*<sub>5%</sub><sup>*fix*</sup> | 1.4410 × 10<sup>−2</sup> | 620.5108% | 6.2173 × 10<sup>−2</sup> |  | ——— |
| *k*<sub>5</sub> | 5.0 × 10<sup>−2</sup> | *DS*<sub>0%</sub> | 4.8876 × 10<sup>−2</sup> | 2.2483% | 1.1774 × 10<sup>−2</sup> | ✓ * ‡ | (4.7761 × 10<sup>−2</sup>, 5.0017 × 10<sup>−2</sup>) |
|  |  | *DS*<sub>5%</sub> | 4.7030 × 10<sup>−2</sup> | 5.9396% | 1.2385 × 10<sup>−2</sup> | ✓ * ‡ | (4.5902 × 10<sup>−2</sup>, 4.8186 × 10<sup>−2</sup>) |
|  |  | *DS*<sub>5%</sub><sup>*fix*</sup> | 4.6789 × 10<sup>−2</sup> | 6.4219% | 1.0100 × 10<sup>−2</sup> | ✓ * ‡ | (4.5872 × 10<sup>−2</sup>, 4.7725 × 10<sup>−2</sup>) |
| *k*<sub>6</sub> | 2.0 × 10<sup>−3</sup> | *DS*<sub>0%</sub> | 8.260 × 10<sup>−3</sup> | 313.0117% | 1.11475 × 10<sup>−1</sup> |  | ——— |
|  |  | *DS*<sub>5%</sub> | 3.813 × 10<sup>−3</sup> | 90.6495% | 2.39533 × 10<sup>−1</sup> |  | ——— |
|  |  | *DS*<sub>5%</sub><sup>*fix*</sup> | ——— | ——— | ——— |  | ——— |

**Figure 12:**
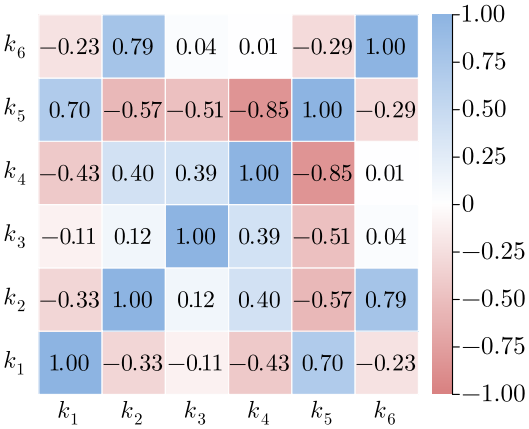
Parameter correlation matrix of the SIR epidemic model evaluated using parameters estimated from *DS*_0%_.

Figure 13(a) presents the normalized FIM eigenvalues, indicating that several values fall below the 10^−3^ heuristic sloppiness threshold. Therefore, we provide the subsequent weak-eigenvector bar decomposition for all three data cases. The bar heights represent the eigenvector coefficients in the parameter basis. When a single parameter dominates an eigenvector, that direction is primarily influenced by that parameter. The weak-eigenvector decomposition in Figure 13(b) enables clear identification of the three unidentifiable parameters: |***v***_4_| is dominated by *k*_3_, |***v***_5_| by *k*_6_, and |***v***_6_| by *k*_4_, whereas *k*_1_, *k*_2_, and *k*_5_ show minimal weights across all three weak eigenvectors. The *DS*_5%_ case (Figure C4 in the supplementary materials) shows a similar pattern, with |***v***_4_| peaking at *k*_3_, |***v***_5_| at *k*_4_, and |***v***_6_| at *k*_6_, and negligible contributions from *k*_1_, *k*_2_, and *k*_5_. In the 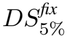 scenario (Figure C6 in the supplementary materials), the eigenvector bar plot is dominated by *k*_4_, with a minor secondary weight on *k*_5_ and near-zero weights on *k*_1_ and *k*_2_. Table 4 presents the 95% confidence intervals for the identifiable parameters. For the three practically identifiable parameters *k*_1_, *k*_2_, and *k*_5_, the local intervals remain tight and finite across all datasets. In the 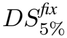 case, because *k*_3_ and *k*_6_ are held fixed, we do not calculate confidence intervals for these parameters. For the *DS*_0%_ and *DS*_5%_ cases, confidence intervals are omitted for *k*_3_, *k*_4_, and *k*_6_ as these parameters are unidentifiable.

**Figure 13:**
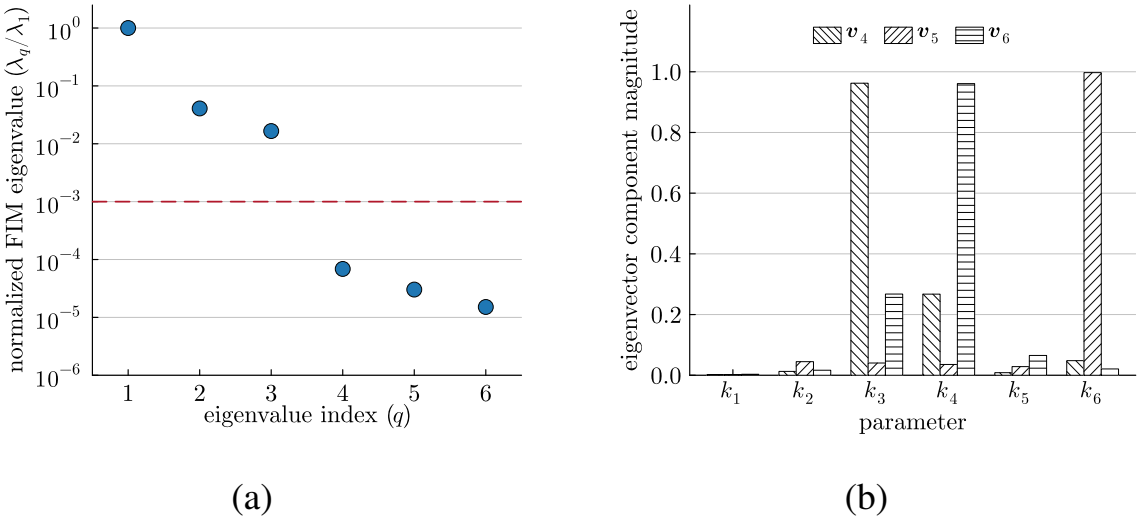
FIM identifiability results for the SIR epidemic model using parameters estimated from *DS*_0%_: (a) normalized eigenvalues (dashed line indicates the 10^−3^ threshold) and (b) component magnitudes of the weak eigenvectors ***v***_4_, ***v***_5_, and ***v***_6_.

## 4 Conclusions

This study integrates a physics-informed neural network (PINN) with moment-closure ordinary differential equations (ODEs) to estimate reaction rate parameters and infer moment trajectories using only first-moment (mean) data. Incorporating moment equations into the training loss function mitigates overfitting to observational noise and enhances the stability of inferred trajectories. In the Lotka-Volterra and gene expression models, mean observations facilitate accurate recovery of unknown reaction rate parameters, as well as unobserved variances and covariances. In contrast, for the SIR model, closely fitting trajectories does not ensure the identifiability of several parameters. Analysis of the local Fisher information matrix (FIM) eigenvalues, weak eigenvectors, and parameter correlations distinguishes identifiable parameters from poorly constrained ones. This approach further assesses whether fixing unidentifiable parameters improves the estimation of the remaining parameters. Our analysis considers the closed moment ODEs as exact and relies on local identifiability diagnostics; therefore, it does not address moment-closure approximation error or global unidentifiability. Future research will extend this methodology to global identifiability analysis and will analyze the impact of moment-closure approximation error on parameter uncertainty.

## Supplementary Materials

### A Lotka-Volterra system

**Table A1:** Reactions and propensities of the Lotka-Volterra system. The true parameters [1] are *k*_1_ = 5.0 × 10^−1^, *k*_2_ = 2.5 × 10^−3^ and *k*_3_ = 3.0 × 10^−1^.

| Reaction | Propensity |
|---|---|
| $A \xrightarrow{k_1} 2A$ | *k*<sub>1</sub>[*A*] |
| $A + B \xrightarrow{k_2} 2B$ | *k*<sub>2</sub>[*A*][*B*] |
| $B \xrightarrow{k_3} \emptyset$ | *k*<sub>3</sub>[*B*] |

**Table A2:**
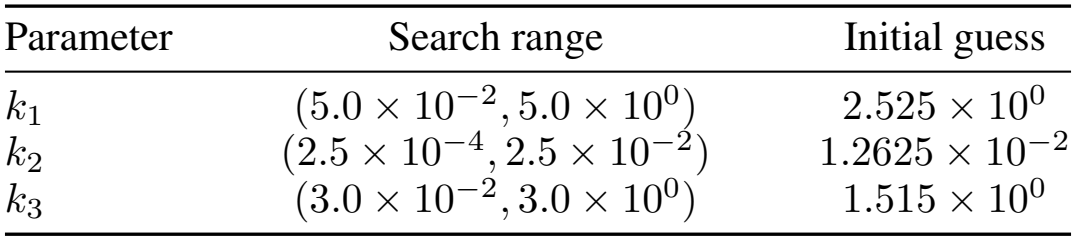
Parameter search ranges and initial guesses for the Lotka-Volterra system.

**Table A3:** Four-stage learning rates, iteration counts, ODE weights ***w***^ode^, and data weights ***w***^data^ for the Lotka-Volterra system.

| Experiment | Stage | Learning rate | Iterations | ***w***<sup>ode</sup> | ***w***<sup>data</sup> |
|---|---|---|---|---|---|
| *DS*<sub>0%</sub> | 1 | 10<sup>−3</sup> | 2 × 10<sup>4</sup> | (0, 0, 0, 0, 0) | (4.0 × 10<sup>−5</sup>, 4.0 × 10<sup>−5</sup>) |
|  | 2 | 10<sup>−4</sup> | 4 × 10<sup>4</sup> | (1, 1, 1, 1, 1) | (4.0 × 10<sup>−5</sup>, 4.0 × 10<sup>−5</sup>) |
|  | 3 | 10<sup>−4</sup> | 6 × 10<sup>4</sup> | (1, 1, 1, 1, 1) | (4.0 × 10<sup>−5</sup>, 4.0 × 10<sup>−5</sup>) |
|  | 4 | 10<sup>−5</sup> | 2 × 10<sup>4</sup> | (1, 1, 1, 1, 1) | (4.0 × 10<sup>−5</sup>, 4.0 × 10<sup>−5</sup>) |
| *DS*<sub>5%</sub> and *DS*<sub>*partial*</sub> | 1 | 10<sup>−3</sup> | 2 × 10<sup>4</sup> | (1, 1, 1, 1, 1) | (4.0 × 10<sup>−6</sup>, 4.0 × 10<sup>−6</sup>) |
|  | 2 | 10<sup>−4</sup> | 4 × 10<sup>4</sup> | (1, 1, 1, 1, 1) | (4.0 × 10<sup>−7</sup>, 4.0 × 10<sup>−7</sup>) |
|  | 3 | 10<sup>−4</sup> | 6 × 10<sup>4</sup> | (1, 1, 1, 1, 1) | (4.0 × 10<sup>−7</sup>, 4.0 × 10<sup>−7</sup>) |
|  | 4 | 10<sup>−5</sup> | 2 × 10<sup>4</sup> | (1, 1, 1, 1, 1) | (4.0 × 10<sup>−7</sup>, 4.0 × 10<sup>−7</sup>) |

**Figure A1:**
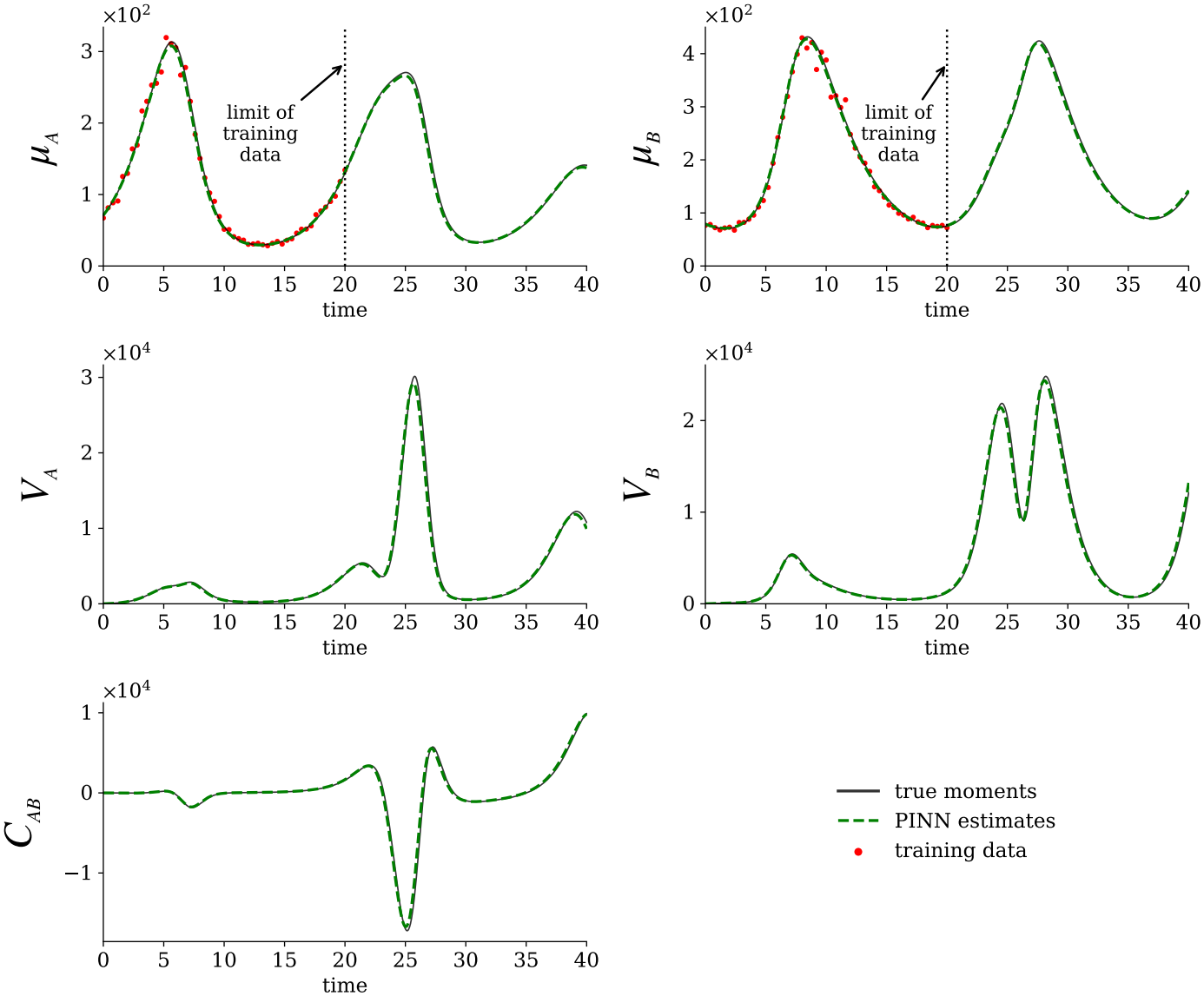
Inferred moment trajectories for the Lotka-Volterra system trained on *DS*_*partial*_.

**Figure A2:**
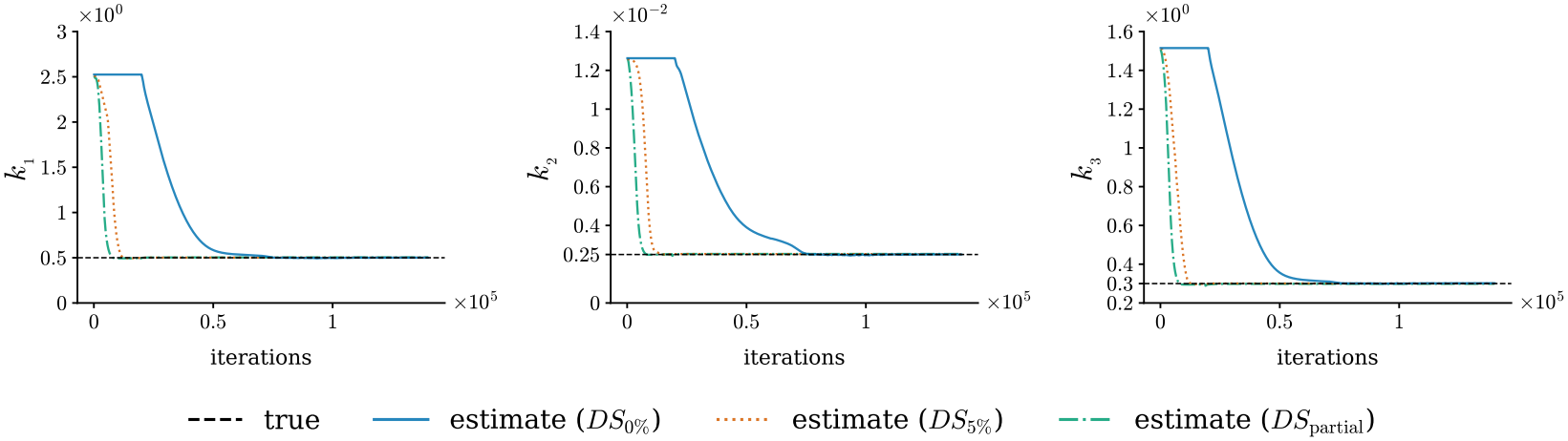
Parameter convergence of the Lotka-Volterra system across three distinct experiments.

**Figure A3:**
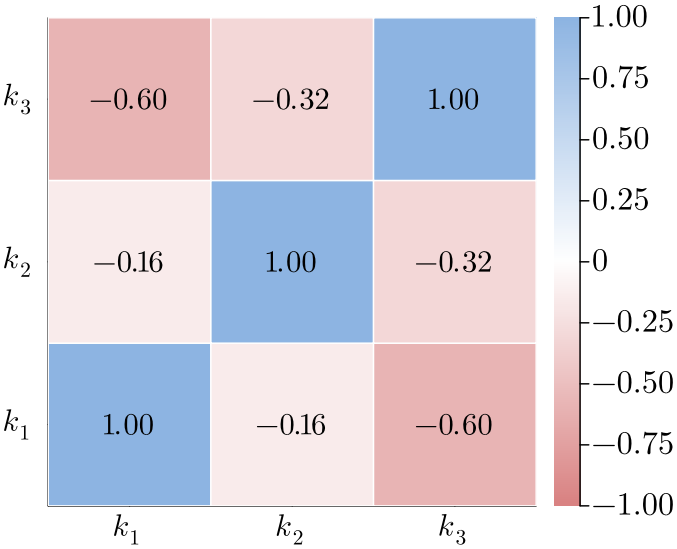
Parameter correlation matrix of the Lotka-Volterra system evaluated using parameters estimated from *DS*_5%_.

**Figure A4:**
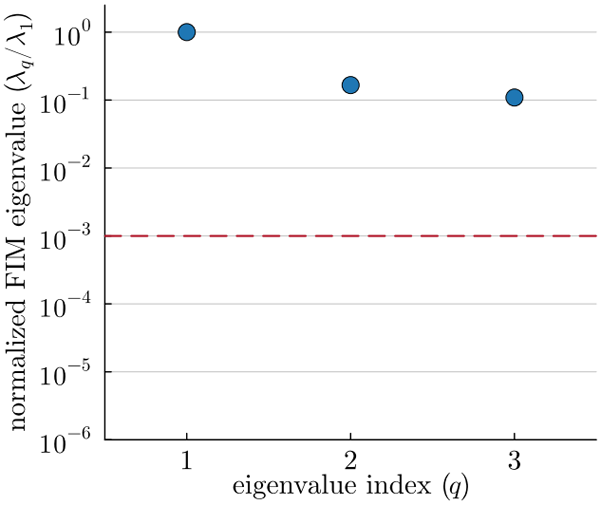
Normalized FIM eigenvalues of the Lotka-Volterra system evaluated using parameters estimated from *DS*_5%_. The dashed line indicates the 10^−3^ sloppiness threshold.

**Figure A5:**
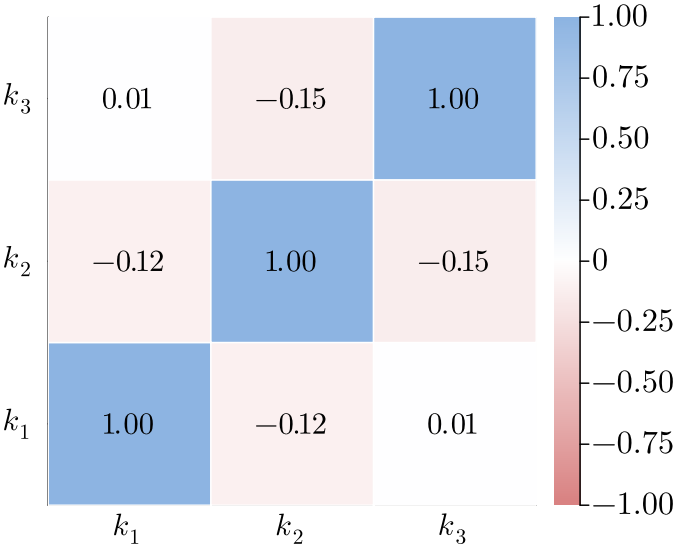
Parameter correlation matrix of the Lotka-Volterra system evaluated using parameters estimated from *DS*_*partial*_.

**Figure A6:**
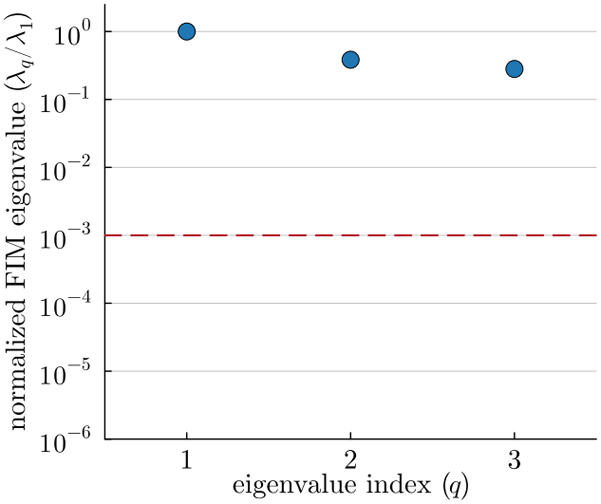
Normalized FIM eigenvalues of the Lotka-Volterra system evaluated using parameters estimated from *DS*_*partial*_. The dashed line indicates the 10^−3^ sloppiness threshold.

### B Gene expression network

**Table B1:** Reactions and propensities of the gene expression network. The true parameters [2] are *k*_1_ = 5.0 × 10^1^, *k*_2_ = 4.0 × 10^0^, *k*_3_ = 5.0 × 10^−1^ and *k*_4_ = 2.0 × 10^−1^.

| Reaction | Propensity |
|---|---|
| $\emptyset \xrightarrow{k_1} R$ | *k*<sub>1</sub> |
| $R \xrightarrow{k_2} R + P$ | *k*<sub>2</sub>[*R*] |
| $R \xrightarrow{k_3} \emptyset$ | *k*<sub>3</sub>[*R*] |
| $P \xrightarrow{k_4} \emptyset$ | *k*<sub>4</sub>[*P*] |

**Table B2:** Parameter search ranges and initial guesses for the gene expression network.

| Parameter | Search range | Initial guess |
|---|---|---|
| *k*<sub>1</sub> | (0, 2.5 × 10<sup>2</sup>) | 1.25 × 10<sup>2</sup> |
| *k*<sub>2</sub> | (0, 2.0 × 10<sup>1</sup>) | 1.0 × 10<sup>1</sup> |
| *k*<sub>3</sub> | (0, 2.5 × 10<sup>0</sup>) | 1.25 × 10<sup>0</sup> |
| *k*<sub>4</sub> | (0, 2.5 × 10<sup>0</sup>) | 1.25 × 10<sup>0</sup> |

**Table B3:** Four-stage learning rates, iteration counts, ODE weights ***w***^ode^ and data weights ***w***^data^ for the gene expression network.

| Experiment | Stage | Learning rate | Iterations | ***w***<sup>ode</sup> | ***w***<sup>data</sup> |
|---|---|---|---|---|---|
| *DS*<sub>0%</sub> | 1 | 10<sup>−3</sup> | 1 × 10<sup>4</sup> | (0, 0, 0, 0, 0) | (1.0 × 10<sup>−4</sup>, 2.5 × 10<sup>−7</sup>) |
|  | 2 | 10<sup>−4</sup> | 2 × 10<sup>4</sup> | (1, 1, 1, 1, 1) | (1.0 × 10<sup>−4</sup>, 2.5 × 10<sup>−7</sup>) |
|  | 3 | 10<sup>−4</sup> | 2 × 10<sup>4</sup> | (1, 1, 1, 1, 1) | (1.0 × 10<sup>−4</sup>, 2.5 × 10<sup>−7</sup>) |
|  | 4 | 10<sup>−5</sup> | 1 × 10<sup>4</sup> | (1, 1, 1, 1, 1) | (1.0 × 10<sup>−4</sup>, 2.5 × 10<sup>−7</sup>) |
| *DS*<sub>5%</sub> and *DS*<sub>*partial*</sub> | 1 | 10<sup>−3</sup> | 1 × 10<sup>4</sup> | (10, 10, 0, 0, 0) | (1.0 × 10<sup>−4</sup>, 2.5 × 10<sup>−7</sup>) |
|  | 2 | 10<sup>−4</sup> | 2 × 10<sup>4</sup> | (10, 10, 0, 0, 0) | (1.0 × 10<sup>−4</sup>, 2.5 × 10<sup>−7</sup>) |
|  | 3 | 10<sup>−4</sup> | 2 × 10<sup>4</sup> | (10, 10, 0.1, 0.1, 0.1) | (1.0 × 10<sup>−4</sup>, 2.5 × 10<sup>−7</sup>) |
|  | 4 | 10<sup>−5</sup> | 1 × 10<sup>4</sup> | (10, 10, 0.1, 0.1, 0.1) | (1.0 × 10<sup>−4</sup>, 2.5 × 10<sup>−7</sup>) |

**Figure B1:**
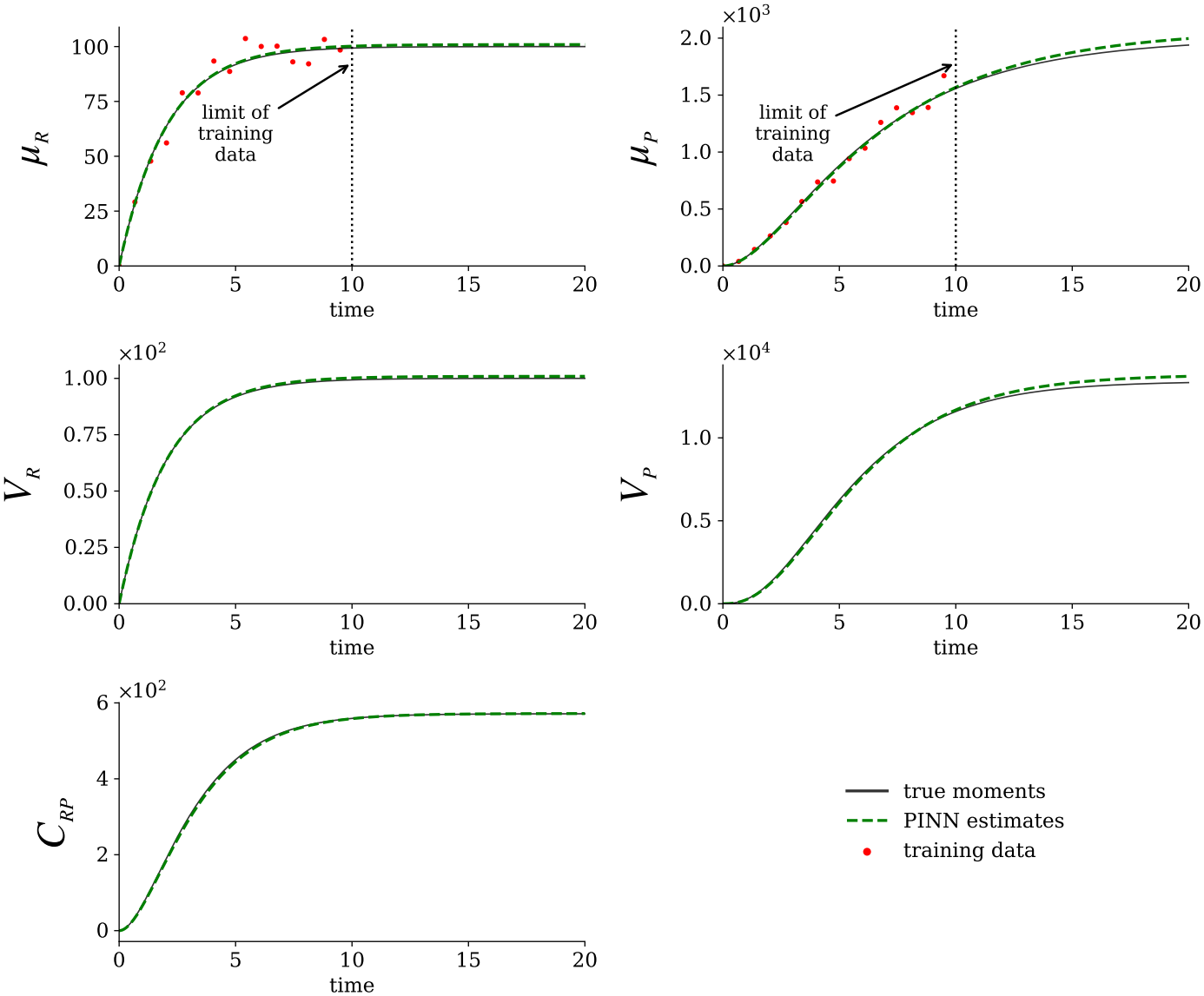
Inferred moment trajectories for the gene expression network trained on *DS*_*partial*_.

**Figure B2:**
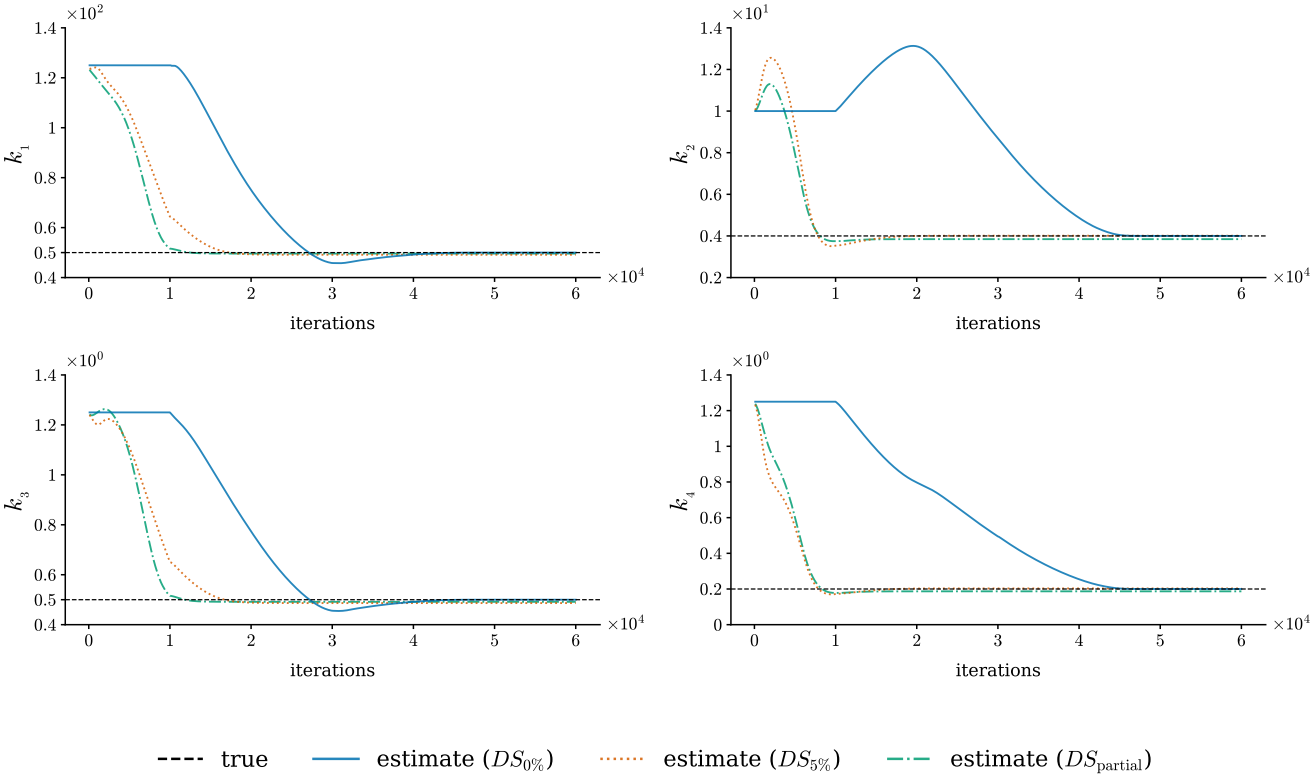
Parameter convergence of the gene expression network across three distinct experiments.

**Figure B3:**
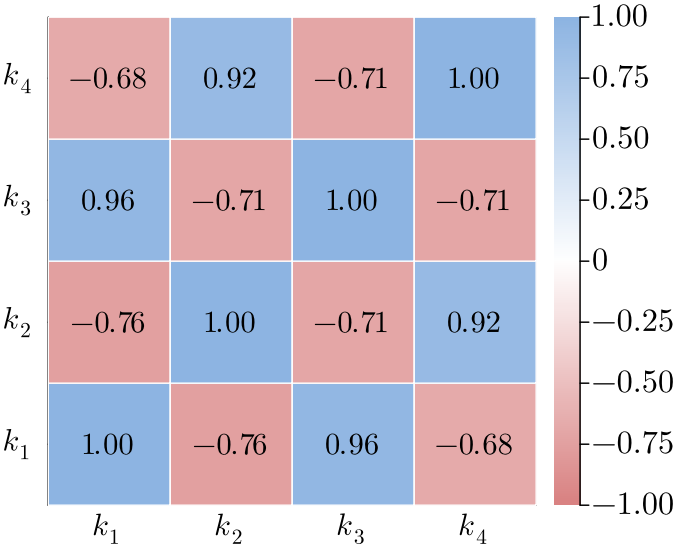
Parameter correlation matrix of the gene expression network evaluated using parameters estimated from *DS*_5%_.

**Figure B4:**
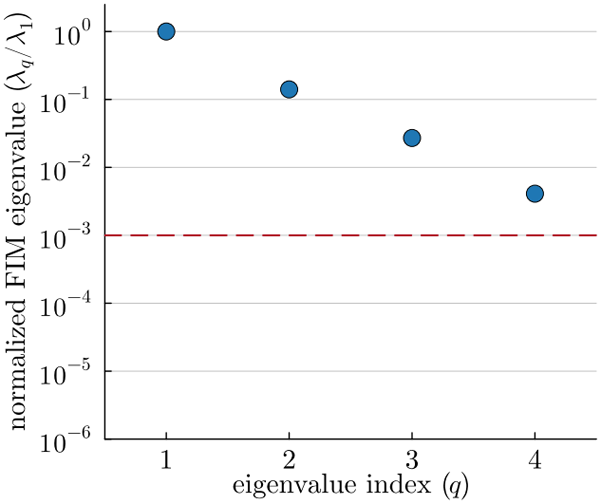
Normalized FIM eigenvalues of the gene expression network evaluated using parameters estimated from *DS*_5%_. The dashed line indicates the 10^−3^ sloppiness threshold.

**Figure B5:**
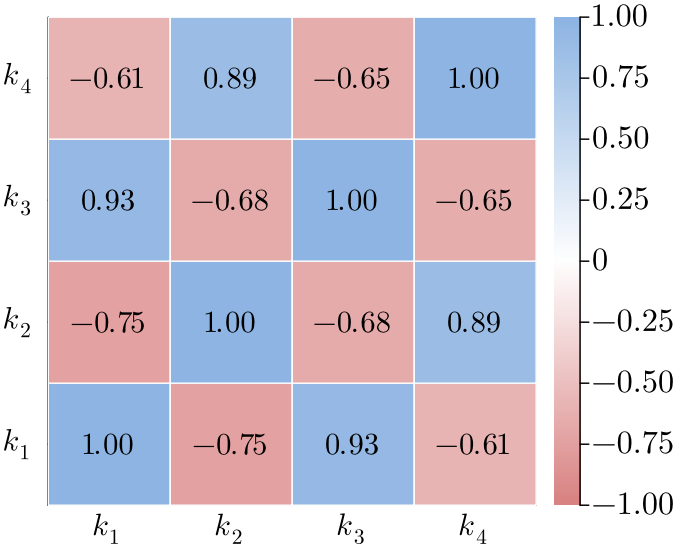
Parameter correlation matrix of the gene expression network evaluated using parameters estimated from *DS*_*partial*_.

**Figure B6:**
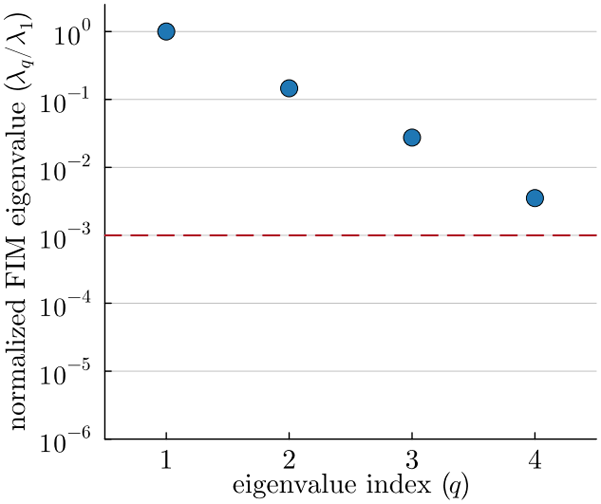
Normalized FIM eigenvalues of the gene expression network evaluated using parameters estimated from *DS*_*partial*_. The dashed line indicates the 10^−3^ sloppiness threshold.

### C SIR epidemic model

**Table C1:** Reactions and propensities of the SIR epidemic model. The periodic contact rate is *β*(*t*) = *k*_1_ (1 + 0.6 sin(*πt/*3)), where the sinusoidal forcing is known, and only the baseline rate *k*_1_ is estimated. The true parameters [3] are *k*_1_ = 3.0 × 10^−3^, *k*_2_ = 2.0 × 10^−2^, *k*_3_ = 7.0 × 10^−3^, *k*_4_ = 2.0 × 10^−3^, *k*_5_ = 5.0 × 10^−2^, and *k*_6_ = 2.0 × 10^−3^.

| Reaction | Propensity |
|---|---|
| $S + I \xrightarrow{\beta(t)} 2I$ | *β*(*t*)[*S*][*I*] |
| $I \xrightarrow{k_2} R$ | *k*<sub>2</sub>[*I*] |
| $R \xrightarrow{k_3} S$ | *k*<sub>3</sub>[*R*] |
| $S \xrightarrow{k_4} \emptyset$ | *k*<sub>4</sub>[*S*] |
| $I \xrightarrow{k_5} \emptyset$ | *k*<sub>5</sub>[*I*] |
| $R \xrightarrow{k_6} \emptyset$ | *k*<sub>6</sub>[*R*] |

**Table C2:** Parameter search ranges and initial guesses for the SIR epidemic model.

| Parameter | Search range | Initial guess |
|---|---|---|
| *k*<sub>1</sub> | (1.0 × 10<sup>−4</sup>, 1.0 × 10<sup>−1</sup>) | 5.005 × 10<sup>−2</sup> |
| *k*<sub>2</sub> | (1.0 × 10<sup>−3</sup>, 5.0 × 10<sup>−1</sup>) | 2.505 × 10<sup>−1</sup> |
| *k*<sub>3</sub> | (1.0 × 10<sup>−4</sup>, 1.0 × 10<sup>−1</sup>) | 5.005 × 10<sup>−2</sup> |
| *k*<sub>4</sub> | (1.0 × 10<sup>−4</sup>, 1.0 × 10<sup>−1</sup>) | 5.005 × 10<sup>−2</sup> |
| *k*<sub>5</sub> | (1.0 × 10<sup>−3</sup>, 5.0 × 10<sup>−1</sup>) | 2.505 × 10<sup>−1</sup> |
| *k*<sub>6</sub> | (1.0 × 10<sup>−4</sup>, 1.0 × 10<sup>−1</sup>) | 5.005 × 10<sup>−2</sup> |

**Table C3:** Four-stage learning rates, iteration counts, ODE weights ***w***^ode^ and data weights ***w***^data^ for the SIR epidemic model.

| Experiment | Stage | Learning rate | Iterations | ***w***<sup>ode</sup> | ***w***<sup>data</sup> |
|---|---|---|---|---|---|
| *DS*<sub>0%</sub> | 1 | 10<sup>−3</sup> | 2 × 10<sup>4</sup> | (0, 0, 0, 0, 0, 0, 0, 0, 0) | (2.5 × 10<sup>−3</sup>, 5.1 × 10<sup>−3</sup>, 6.25 × 10<sup>−2</sup>) |
|  | 2 | 10<sup>−4</sup> | 4 × 10<sup>4</sup> | (10, 10, 10, 50, 50, 50, 50, 50, 50) | (2.5 × 10<sup>−3</sup>, 5.1 × 10<sup>−3</sup>, 6.25 × 10<sup>−2</sup>) |
|  | 3 | 10<sup>−4</sup> | 6 × 10<sup>4</sup> | (10, 10, 10, 50, 50, 50, 50, 50, 50) | (2.5 × 10<sup>−3</sup>, 5.1 × 10<sup>−3</sup>, 6.25 × 10<sup>−2</sup>) |
|  | 4 | 10<sup>−5</sup> | 2 × 10<sup>4</sup> | (10, 10, 10, 50, 50, 50, 50, 50, 50) | (2.5 × 10<sup>−3</sup>, 5.1 × 10<sup>−3</sup>, 6.25 × 10<sup>−2</sup>) |
| *DS*<sub>5%</sub> and *DS*<sub>5%</sub><sup>*fix*</sup> | 1 | 10<sup>−3</sup> | 2 × 10<sup>4</sup> | (0, 0, 0, 0, 0, 0, 0, 0, 0) | (4.0 × 10<sup>−5</sup>, 4.0 × 10<sup>−5</sup>, 4.0 × 10<sup>−5</sup>) |
|  | 2 | 10<sup>−4</sup> | 4 × 10<sup>4</sup> | (20, 20, 20, 50, 50, 50, 50, 50, 50) | (4.0 × 10<sup>−5</sup>, 4.0 × 10<sup>−5</sup>, 4.0 × 10<sup>−5</sup>) |
|  | 3 | 10<sup>−4</sup> | 6 × 10<sup>4</sup> | (20, 20, 20, 50, 50, 50, 50, 50, 50) | (4.0 × 10<sup>−5</sup>, 4.0 × 10<sup>−5</sup>, 4.0 × 10<sup>−5</sup>) |
|  | 4 | 10<sup>−5</sup> | 2 × 10<sup>4</sup> | (20, 20, 20, 50, 50, 50, 50, 50, 50) | (4.0 × 10<sup>−5</sup>, 4.0 × 10<sup>−5</sup>, 4.0 × 10<sup>−5</sup>) |

**Figure C1:**
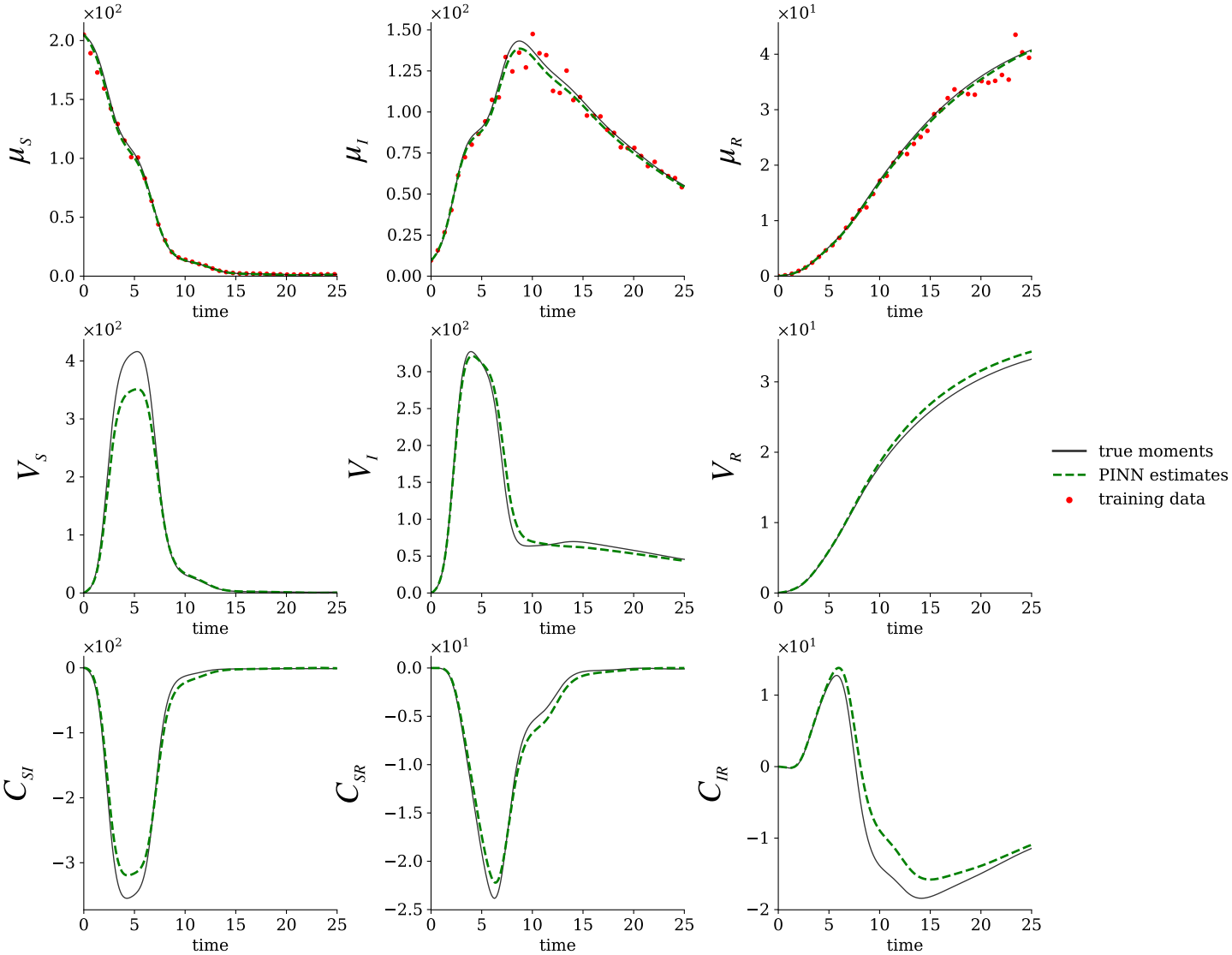
Inferred moment trajectories for the SIR epidemic model trained on 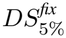.

**Figure C2:**
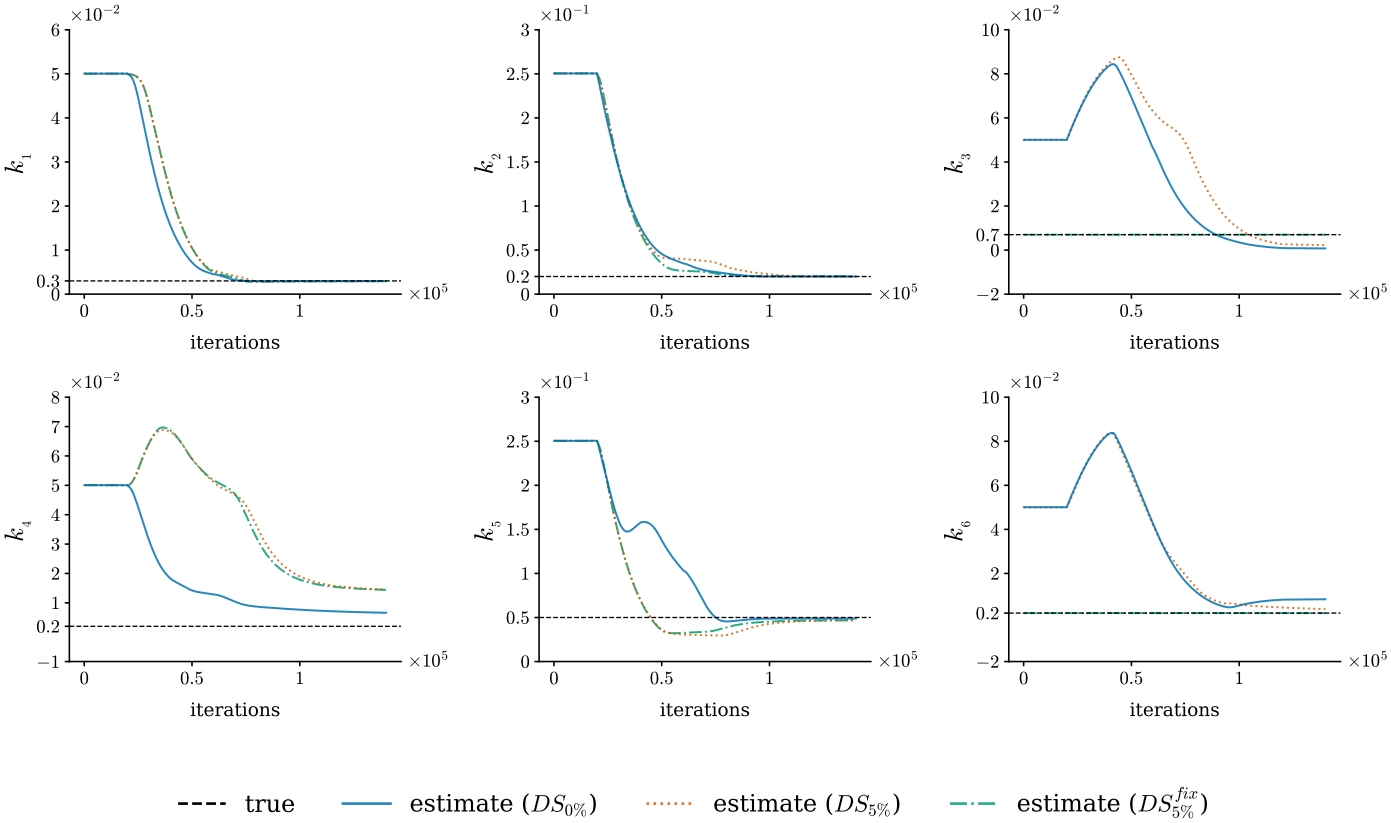
Parameter convergence of the SIR epidemic model across three distinct experiments.

**Figure C3:**
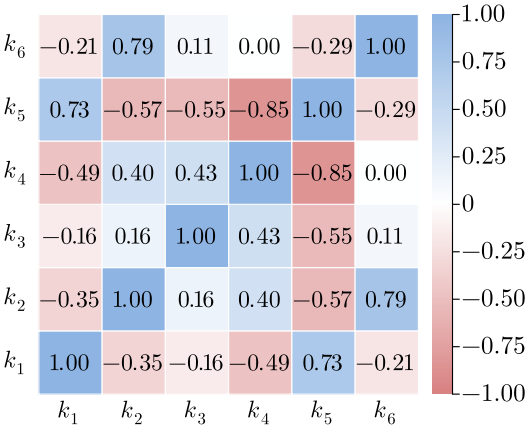
Parameter correlation matrix of the SIR epidemic model evaluated using parameters estimated from *DS*_5%_.

**Figure C4:**
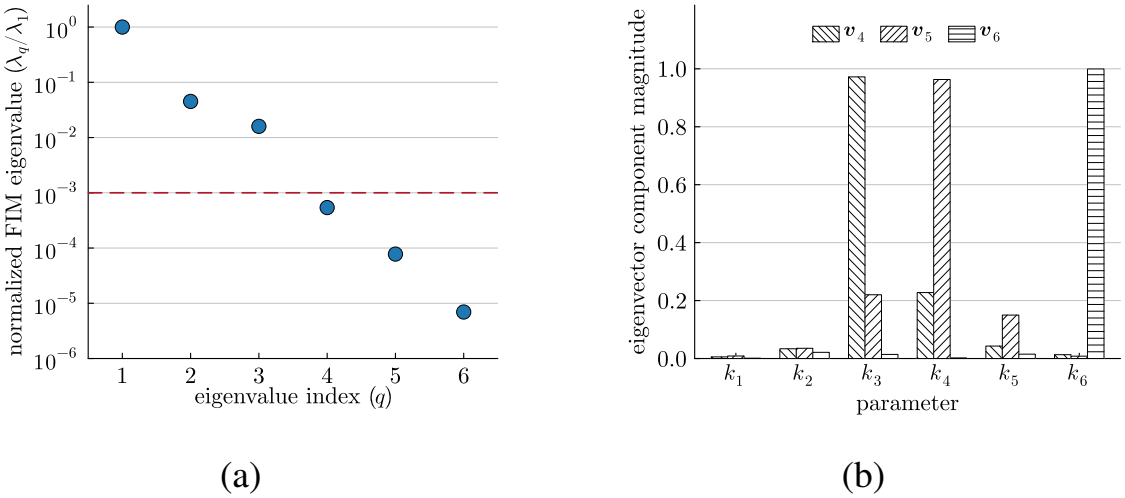
FIM identifiability results for the SIR epidemic model using parameters estimated from *DS*_5%_: (a) normalized eigenvalues (dashed line indicates the 10^−3^ threshold) and (b) component magnitudes of the weak eigenvectors ***v***_4_, ***v***_5_, and ***v***_6_.

**Figure C5:**
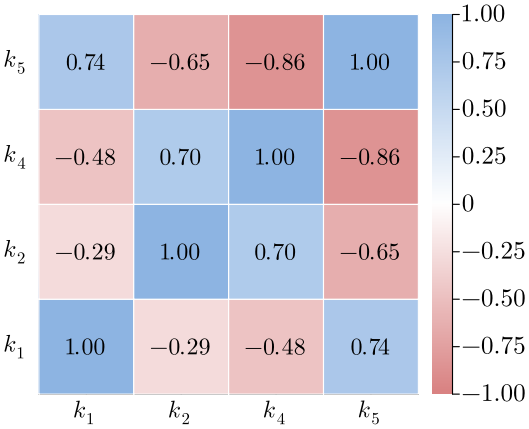
Parameter correlation matrix of the SIR epidemic model evaluated using parameters estimated from 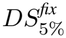.

**Figure C6:**
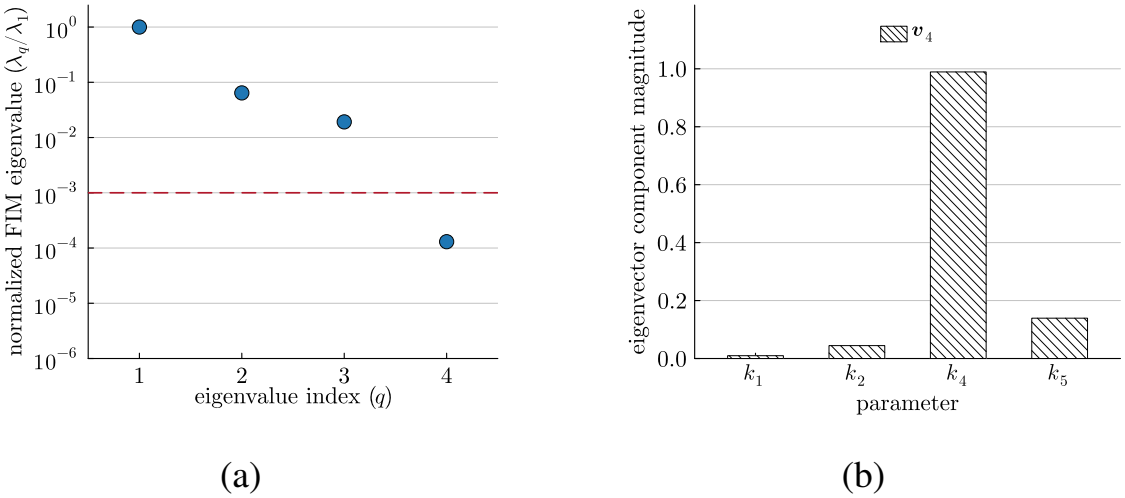
FIM identifiability results for the SIR epidemic model using parameters estimated from 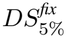: (a) normalized eigenvalues (dashed line indicates the 10^−3^ threshold) and (b) component magnitudes of the weak eigenvector ***v***_4_.

### D Collocation points and residual scaling

**Table D1:** Time domains, numbers of interior collocation points, and ODE residual scaling factors *c*_*d*_ for all experiments. Each run includes the two domain endpoints, and the observation time points serve as anchors. Each ODE residual *d* is divided by *c*_*d*_ before squaring and weighting by 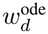.

| Model | Experiment | Time domain | Interior points | Residual scaling factors (*c*<sub>1</sub>, . . . , *c*<sub>*D*</sub>) |
|---|---|---|---|---|
| Lotka-Volterra | *DS*<sub>0%</sub> and *DS*<sub>5%</sub> | [0, 40] | 4000 | (500, 500, 40000, 40000, 40000) |
|  | *DS*<sub>*partial*</sub> | [0, 20] | 2000 | (500, 500, 40000, 40000, 40000) |
| Gene expression | *DS*<sub>0%</sub> and *DS*<sub>5%</sub> | [0, 20] | 2000 | (100, 2000, 100, 10000, 500) |
|  | *DS*<sub>*partial*</sub> | [0, 10] | 2000 | (100, 2000, 100, 10000, 500) |
| SIR epidemic | *DS*<sub>0%</sub> | [0, 25] | 2500 | (200, 140, 40, 400, 350, 300, 350, 100, 300) |
|  | *DS*<sub>5%</sub> and *DS*<sub>5%</sub><sup>*fix*</sup> | [0, 25] | 2500 | (250, 250, 250, 500, 500, 500, 500, 500, 500) |

